# Decoupled Host–Microbiome Associations in Saliva Distinguish Long COVID

**DOI:** 10.64898/2026.12.10.772981

**Authors:** Marcelo Freire, Michele Matsuoka, Hyesun Jang, Catalina Garcia, Yu Qian, Yanbao Yu, Allan Phillips, Kelly L Miners, Kristin Ladell, Samantha A Jones, Simon Kollnberger, Christopher L. Dupont, Michael B VanElzakker, Helen E Davies, David A. Price

**Affiliations:** Genomic Medicine and Infectious Diseases, J. Craig Venter Institute, La Jolla, CA, USA; Department of Chemistry & Biochemistry, University of Delaware, Newark, DE, USA; Division of Infection and Immunity, Cardiff University School of Medicine, University Hospital of Wales, Cardiff, UK; Department of Respiratory Medicine, University Hospital Llandough, Penarth, UK; PolyBio Research Foundation, Medford, MA, USA; Division of Neurotherapeutics, Massachusetts General Hospital, Harvard Medical School, Boston, MA, USA; Systems Immunity Research Institute, Cardiff University School of Medicine, University Hospital of Wales, Cardiff, UK

## Abstract

Long COVID affects a substantial minority after SARS-CoV-2 infection, yet its chronic-phase biology, and the compartment in which it is most legible, remain unresolved. We profiled matched saliva and plasma from 140 Cardiff participants (70 Long COVID, 70 control) across the salivary microbiome, SARS-CoV-2 antibodies, a 45-plex cytokine panel and saliva proteomics. Contrary to the persistent-inflammation model, the innate effector arm of saliva was depleted rather than activated. 36 of 71 differentially abundant proteins were lower in Long COVID, with all eight a priori neutrophil-granule members reduced (median 1.44-fold, P = 0.0018) and 35 of 45 a priori phagocyte-machinery proteins lower (binomial P = 2 × 10⁻⁴), while epithelial-junction and mucin proteins rose. The humoral and the innate-effector functions were reciprocally correlated in cases (ρ = −0.36, P = 0.003), not in controls. We therefore define the chronic-phase lesion as a compartment-specific deficit of innate antimicrobial and phagocyte effector proteins alongside an intact-to-elevated humoral response, not systemic immunosuppression. The oral microbiome community by itself was altered (R² = 0.040, P = 0.001), including two genera higher in disease, *Leptotrichia* (4.8% versus 26.9%, q = 0.0077) and *Fusobacterium* (31.7% versus 56.7%, q = 0.030). The host–microbe associations showed genus–protein edge reversed directions, and the *Streptococcus*–S100 association inverted from r = −0.53 to +0.18 (P = 0.001). Genus–genus co-abundance was likewise sparser in disease (10 edges versus 14 at |r| ≥ 0.3, mean |r| 0.168 versus 0.207), with one pair surviving correction as differentially rewired, *Leptotrichia*–*Streptococcus* (q = 0.027; Fig. S1). A classifier combining nine salivary coronavirus antigen measurements with salivary protein module scores separated Long COVID from control at an area under the curve of 0.89. Long COVID is readable in saliva, in a locally disarmed innate compartment and lost host–commensal coupling.

## Introduction

Post-acute sequelae of SARS-CoV-2 infection — Long COVID — affect a substantial minority of infected individuals, and systematic review with meta-analysis of observational studies places global prevalence at population scale^1^. Affected individuals report persistent fatigue, dyspnea, cognitive impairment and autonomic dysfunction lasting years. Long COVID is not historically unprecedented; post-acute sequelae have followed epidemics repeatedly^2^, and it sits alongside other infection-associated chronic illnesses whose mechanisms remain under active investigation^3,74^. Despite the burden, diagnosis remains clinical and exclusionary: no laboratory test confirms the condition, stratifies its severity, or reliably distinguishes it from related conditions.

Efforts to define a molecular signature have concentrated on blood. Immune profiling of peripheral blood has identified differences in myeloid and lymphocyte populations, exaggerated humoral responses to SARS-CoV-2, elevated antibody responses to unrelated herpesviruses and reduced cortisol^4^. A multi-omic analysis of a hospitalized cohort derived a recovery factor predicting subsequent Long COVID^5^, and pro-thrombotic analytes with platelet activation have been associated with post-acute sequelae^6^. Immune dysregulation with autoimmune features has been described^7^, and one synthesis frames the condition as a disorder of impaired innate immune resolution rather than of ongoing activation^8^. Against that volume of blood-based work, systematic review of biomarkers across infection-associated chronic illnesses finds candidates numerous but rarely replicated^3^ — a reproducibility problem this study was designed to challenge.

Several non-mutually-exclusive mechanistic hypotheses have been proposed, including viral persistence, immune dysregulation, reactivation of latent pathogens, microbiome disruption and barrier dysfunction^74^. Viral persistence is the most directly evidenced: SARS-CoV-2 components have been detected in tissue long after acute infection^9^, anti-nucleocapsid and anti-spike antibody trajectories differ between people with post-COVID condition and those who recover^10^, and blood and tissue can give different answers about both immune response and residual virus^75^. That divergence motivates looking beyond blood.

While most studies assay peripheral blood, saliva is another readily accessible biofluid with the advantage of being entirely noninvasive, and it may offer biological insight that blood does not. Saliva contains locally produced secretory IgA and carries an oral microbial community responsive to systemic inflammatory state. Salivary biomarkers have established diagnostic utility in Sjögren’s syndrome^13^, chronic obstructive pulmonary disease^14^ and periodontal disease, and are being extended by machine-learning approaches^15^. Directly relevant here, salivary cortisol profiling revealed hypothalamic–pituitary–adrenal dysregulation in Long COVID that serum measurements had missed^16^ — saliva reports the free, unbound fraction whereas serum reports total cortisol including the chaperone-bound pool — and salivary analytes have been proposed for both diagnosis and severity stratification in pediatric Long COVID^17^. Whether the adult salivary compartment carries a Long COVID signature independent of blood has not been established.

Our earlier work on convalescent COVID-19 found persistent inflammatory patterns in matched saliva and plasma 20–90 days after symptom resolution, including salivary neutrophil markers and plasma clotting factors correlating with acute severity, and higher IgA concentrations in saliva than plasma^18^. Having shown that the salivary compartment is altered weeks after acute infection, we asked what it looks like in chronic disease, and specifically whether the mucosal antibody repertoire, the oral microbial community and the salivary proteome are altered together.

We profiled matched saliva and plasma from a cohort of 140 adult donors with five assay platforms: coronavirus antibodies, a 45-plex cytokine panel, salivary 16S microbiome, shotgun salivary proteomics and an IgA ELISA. The convalescent inflammatory signature does not persist. What distinguishes chronic Long COVID in this cohort is a reorganized mucosal antibody repertoire uncoupled from the systemic compartment, accompanied by an epithelial remodeling program and reduced neutrophil-granule and phagocyte proteins.

These features are sufficient to build a saliva-only classifier and identify the oral mucosa as a compartment where Long COVID is molecularly legible.

## Results

### A demographically balanced cohort with a symptom-derived severity scale

We studied 140 donors — 70 with Long COVID and 70 controls — from the Cardiff Long COVID cohort19, with matched saliva and plasma from each donor (Fig. 1, Table 1). Cases and controls did not differ in age (median 45 versus 43 years, P = 0.44), body-mass index (29.1 versus 26.9 kg m⁻², P = 0.077), sex distribution (74% versus 77% female, P = 0.84) or ethnicity (P = 0.43).

**Fig. 1.**
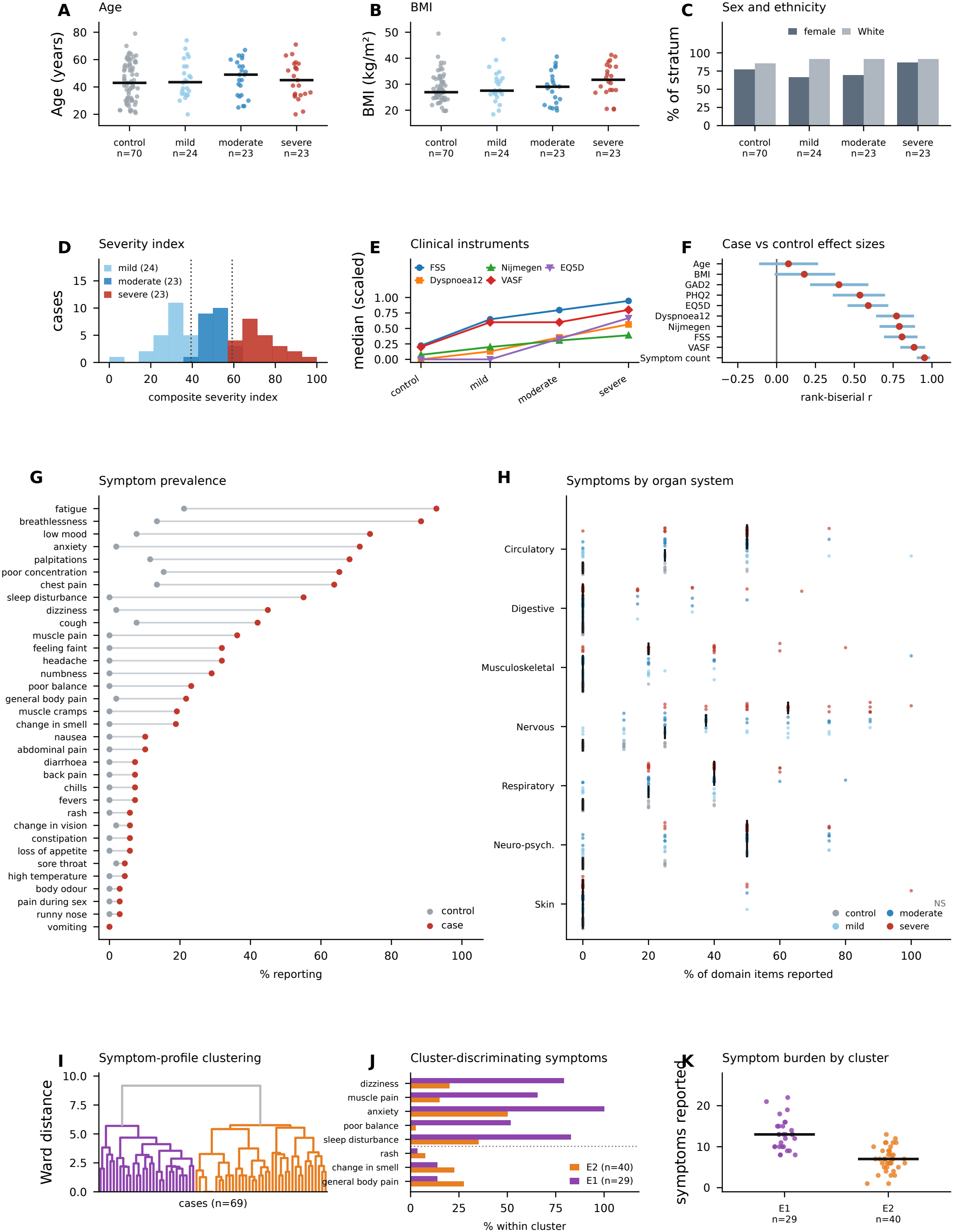
Cohort characteristics, symptom burden and severity stratification. a, Age by severity stratum. b, Body-mass index by stratum. c, Sex and ethnicity composition. d, Distribution of the composite severity index in cases, with tertile cut-points. e, Median scaled score for each clinical instrument by stratum. f, Rank-biserial effect sizes with bootstrap confidence intervals, cases versus controls. g, Prevalence of each of 34 symptoms by group. h, Symptom scores by organ system, expressed as the percentage of items reported within each of seven ICD-chapter categories (scheme from M. Qian and C. Haas Garcia). i, Ward hierarchical clustering of cases on binary symptom profiles (Euclidean distance). j, Symptoms discriminating between the two clusters, shown in both directions. k, Total symptom burden by cluster (Mann–Whitney P = 0.0024). n = 140 donors (70 Long COVID, 70 control). FSS, Fatigue Severity Scale; VASF, visual-analogue fatigue scale.

**Table 1.**
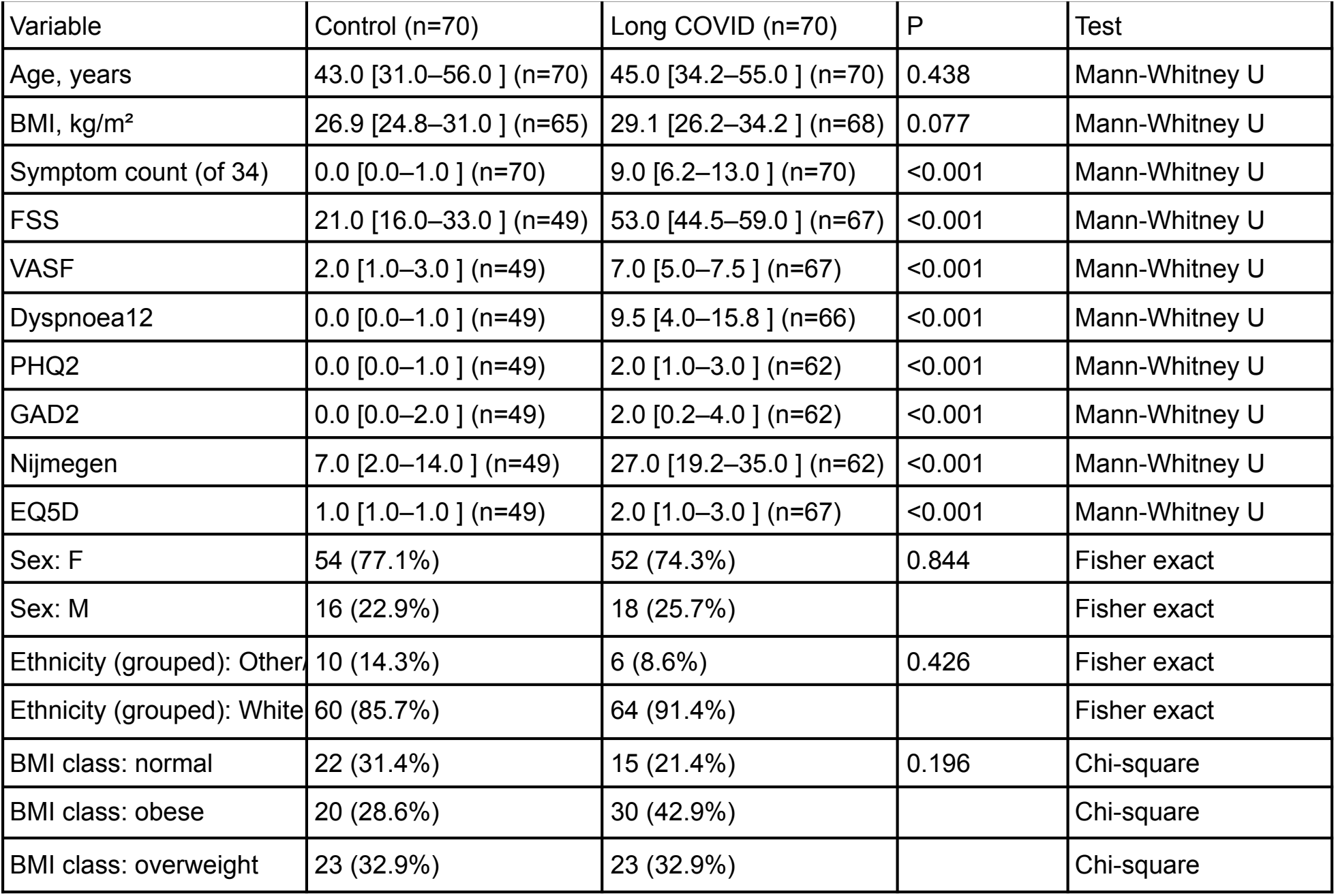
Cohort characteristics. Median [IQR] or n (%). Two-sided Mann–Whitney U for continuous variables, Fisher exact or chi-square for categorical.

| Variable | Control (n=70) | Long COVID (n=70) | P | Test |
|---|---|---|---|---|
| Age, years | 43.0 [31.0–56.0 ] (n=70) | 45.0 [34.2–55.0 ] (n=70) | 0.438 | Mann-Whitney U |
| BMI, kg/m<sup>2</sup> | 26.9 [24.8–31.0 ] (n=65) | 29.1 [26.2–34.2 ] (n=68) | 0.077 | Mann-Whitney U |
| Symptom count (of 34) | 0.0 [0.0–1.0 ] (n=70) | 9.0 [6.2–13.0 ] (n=70) | <0.001 | Mann-Whitney U |
| FSS | 21.0 [16.0–33.0 ] (n=49) | 53.0 [44.5–59.0 ] (n=67) | <0.001 | Mann-Whitney U |
| VASF | 2.0 [1.0–3.0 ] (n=49) | 7.0 [5.0–7.5 ] (n=67) | <0.001 | Mann-Whitney U |
| Dyspnoea12 | 0.0 [0.0–1.0 ] (n=49) | 9.5 [4.0–15.8 ] (n=66) | <0.001 | Mann-Whitney U |
| PHQ2 | 0.0 [0.0–1.0 ] (n=49) | 2.0 [1.0–3.0 ] (n=62) | <0.001 | Mann-Whitney U |
| GAD2 | 0.0 [0.0–2.0 ] (n=49) | 2.0 [0.2–4.0 ] (n=62) | <0.001 | Mann-Whitney U |
| Nijmegen | 7.0 [2.0–14.0 ] (n=49) | 27.0 [19.2–35.0 ] (n=62) | <0.001 | Mann-Whitney U |
| EQ5D | 1.0 [1.0–1.0 ] (n=49) | 2.0 [1.0–3.0 ] (n=67) | <0.001 | Mann-Whitney U |
| Sex: F | 54 (77.1%) | 52 (74.3%) | 0.844 | Fisher exact |
| Sex: M | 16 (22.9%) | 18 (25.7%) |  | Fisher exact |
| Ethnicity (grouped): Other/[illegible] | 10 (14.3%) | 6 (8.6%) | 0.426 | Fisher exact |
| Ethnicity (grouped): White | 60 (85.7%) | 64 (91.4%) |  | Fisher exact |
| BMI class: normal | 22 (31.4%) | 15 (21.4%) | 0.196 | Chi-square |
| BMI class: obese | 20 (28.6%) | 30 (42.9%) |  | Chi-square |
| BMI class: overweight | 23 (32.9%) | 23 (32.9%) |  | Chi-square |

**Table 2.** Salivary protein modules.

| Module | n | Median case β | q | Direction |
|---|---|---|---|---|
| Epithelial junction / adhes | 9 | +0.55 | 3.6 × 10<sup>−6</sup> | up in disease |
| Mucin / glycocalyx | 8 | +0.80 | 4.9 × 10<sup>−4</sup> | up in disease |
| Neutrophil granule | 12 | −0.58 | 5.5 × 10<sup>−4</sup> | up in health |
| Rho-GTPase / phagocyte cytoskeleton | 10 | −0.60 | 3.6 × 10<sup>−6</sup> | up in health |
| Redox / antioxidant | 7 | −0.07 | 0.148 | n.s. |

Because participants completed different subsets of the clinical questionnaires, we derived an overall severity score — the Composite Symptom Severity Index (CSSI) — directly from the instruments each participant did complete. The CSSI is the mean of six within-case percentile-ranked components — Symptom count, Fatigue Severity Scale (FSS), visual-analogue fatigue, Dyspnoea-12, Nijmegen and EQ-5D — and has acceptable internal consistency (Cronbach’s α = 0.72). Tertiles of the CSSI defined mild, moderate and severe strata (n = 24, 23 and 23) with controls as a fourth reference stratum. Every component increased monotonically across strata (Kruskal–Wallis P ≤ 3.2 × 10⁻⁵), while age, BMI, sex and ethnicity did not differ (P ≥ 0.077), establishing the CSSI as symptom-driven rather than a demographic proxy (Fig. 1a–f).

Cases reported a median of 9 of 34 symptoms versus 0 in controls (P = 2.1 × 10⁻²³), with all 34 symptoms enriched in cases (Fig. 1g). Grouping symptoms into seven organ-system categories, six differed across severity strata (Benjamini–Hochberg q ≤ 2.0 × 10⁻⁴); the nervous-system category correlated most strongly with severity (Spearman ρ = 0.81) and the skin category not at all (ρ = 0.22, q = 0.076) (Fig. 1h).Unsupervised clustering of binary symptom profiles identified two case clusters whose structure exceeded a prevalence-preserving null (P = 0.005, 200 permutations). The clusters separate principally on symptom burden rather than symptom quality: 24 of 28 symptoms are more prevalent in the higher-burden cluster, and after adjustment for total symptom count only headache and general body pain remain associated with cluster membership (q = 0.044) (Fig. 1i–k). We therefore treat these as burden strata, not distinct endotypes.

### The salivary microbial community is altered in participants with Long COVID

Oral dysbiosis has been reported across inflammatory and post-infectious conditions^3,19,20^. Long-read nanopore sequencing with species-level Emu profiling yielded 116 taxa across 130 donors passing quality filters (67 Long COVID, 63 control). Alpha diversity did not differ by group or grade with severity (Shannon 2.52 versus 2.62, P = 0.063; Fig. 2a), so the community is not simply depauperate in disease.Community composition did differ. Bray–Curtis PERMANOVA on genus-level profiles gave F = 5.36, R² = 0.040, P = 0.001 (999 permutations; Fig. 2b), and the same test on species-level profiles gave F = 2.45, R² = 0.019, P = 0.019 — a consistent but small effect at both resolutions. Three genera differed after FDR correction, all reduced in Long COVID: *Granulicatella* (CLR difference −2.03, q = 0.007), *Neisseria* (−1.77, q = 0.027) and *Streptococcus* (−0.85, q = 0.022; Fig. 2c and Fig. S8a).

**Fig. 2.**
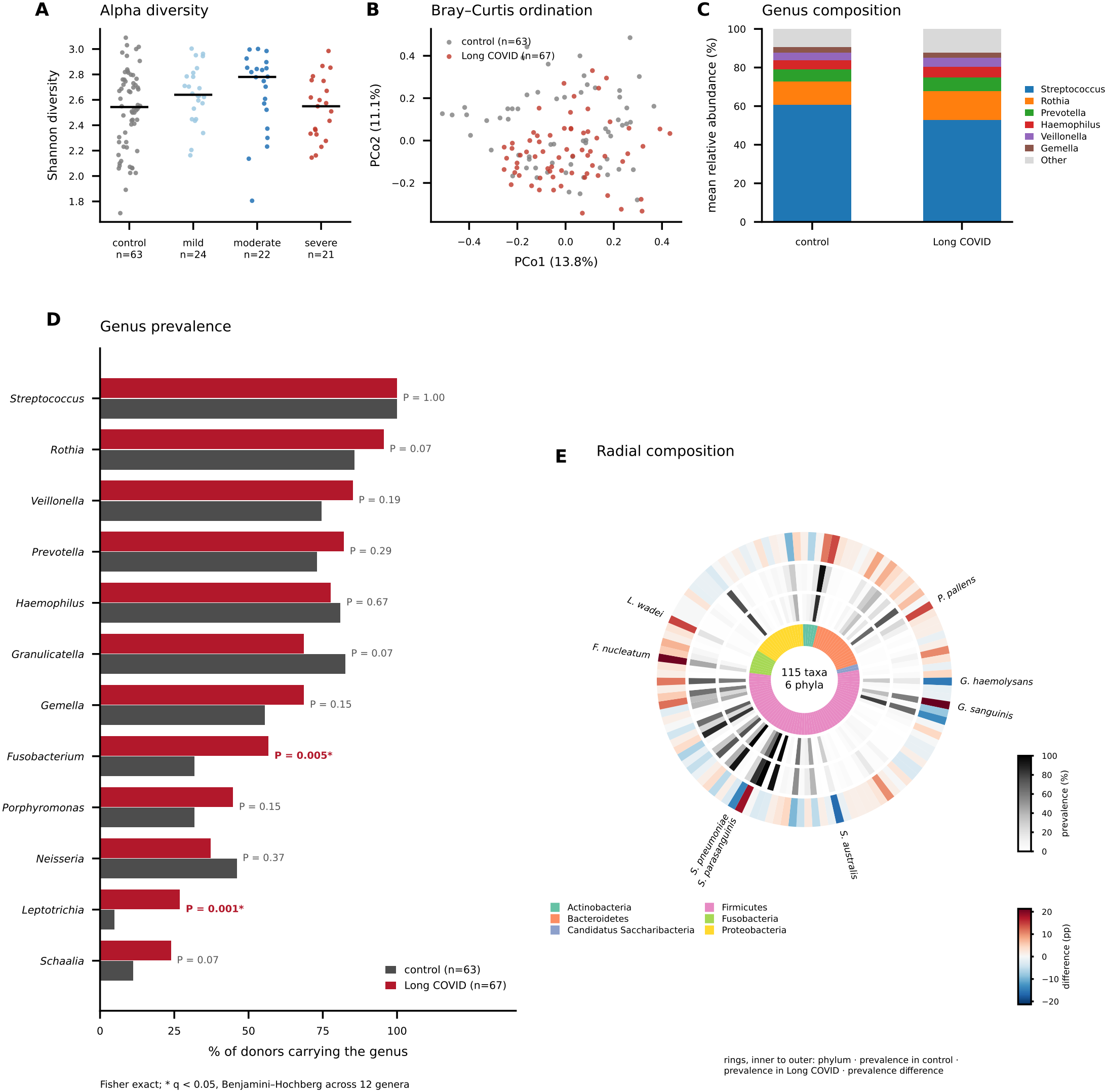
The salivary microbial community in Long COVID. a, Shannon diversity by severity stratum. b, Bray–Curtis principal-coordinates ordination, coloured by group. c, Mean relative abundance of the six most abundant genera and the pooled remainder (60.7% versus 52.8% Streptococcus in control and Long COVID). d, Prevalence of each of the twelve genera carried in the two groups (Fisher exact; asterisk marks q < 0.05 after Benjamini–Hochberg across the twelve). Leptotrichia (4.8% versus 26.9%, q = 0.0077) and Fusobacterium (31.7% versus 56.7%, q = 0.0296) differ. e, Radial composition of 115 taxa across six phyla, with concentric rings encoding, from inner to outer, phylum, prevalence in controls, prevalence in Long COVID, and the prevalence difference in percentage points. Prevalence rather than the ratio of group means is shown because every taxon with a large log-ratio was absent from one group entirely and present at trace abundance in the other. Genus-level differential abundance, the Streptococcus severity gradient and the taxonomic-rank sensitivity analysis are given in Fig. S8. All panels use the same 130 donors (67 Long COVID, 63 control).

Detection of individual genera diverged more sharply than their relative abundance. Two of the twelve genera differed in prevalence after correction across the panel: *Leptotrichia*, carried by 3 of 63 controls and 18 of 67 patients (4.8% versus 26.9%, Fisher exact P = 0.0006, q = 0.0077), and *Fusobacterium*, carried by 20 of 63 controls and 38 of 67 patients (31.7% versus 56.7%, P = 0.0049, q = 0.0296) (Fig. 2d). These are the same two genera with the largest positive abundance differences (Fig. S8a), so the two measures agree in direction and identify the same organisms. Because the cohort carries no periodontal, dental or oral-hygiene covariate, we cannot exclude differential oral health as a contributor, and we do not interpret these as infection-specific. *Streptococcus*, the dominant commensal at 57% of reads, also declined with severity (ρ = −0.28, P = 0.0011; Fig. S8b). In an exploratory analysis of the 12 genera against the 30 salivary cytokines, *Fusobacterium* showed the second-largest increase in mean absolute correlation between groups (0.08 in controls to 0.16 in cases), driven by associations with monocyte- and T-cell-recruiting chemokines that changed sign: MCP1/CCL2 from r = −0.20 to +0.24 and IP10/CXCL10 from −0.02 to +0.26. No cell in that 360-test grid survives correction, so these are reported as hypothesis-generating rather than as findings.

Signal was confined to coarse taxonomy. Differential-abundance testing at every rank recovered the same two significant lineages from phylum through genus, but nothing at species level (smallest q = 0.19 across 33 species tested; Fig. S8c). Genus is therefore the deepest informative rank in these data, and species-level inference is not supported — a limit imposed partly by reference-database resolution, since 13% of taxa carry placeholder species names accounting for 14% of reads. All downstream host–microbe analyses use genus-level centered log-ratio abundances for this reason.

### Salivary IgA is elevated in Long COVID and scales with severity

Antigen-specific IgA against four SARS-CoV-2 antigens was elevated in the saliva of cases against all four targets (Fig. 3a): nucleoprotein (log₂ fold change +1.16, rank-biserial r = 0.335, q = 0.0026), S1 (+0.77, r = 0.304, q = 0.0040), RBD (+0.72, r = 0.281, q = 0.0058) and spike trimer (+0.62, r = 0.259, q = 0.0084). These elevations persisted in logistic models including age, sex and BMI as covariates (q = 0.0009 to 0.021) and showed graded increases across severity strata (Spearman ρ = 0.18 to 0.25, q ≤ 0.032) (Fig. 3b–d). The matched plasma responses did not (Fig. 3). No antigen reached significance after demographic adjustment (q ≥ 0.21) and none showed a severity trend (q ≥ 0.15). Covariate decomposition showed why: in plasma, age was the dominant term for S1 (P = 0.0054) and RBD (P = 0.0038), whereas in saliva case status dominated (Fig. 3d).

**Fig. 3.**
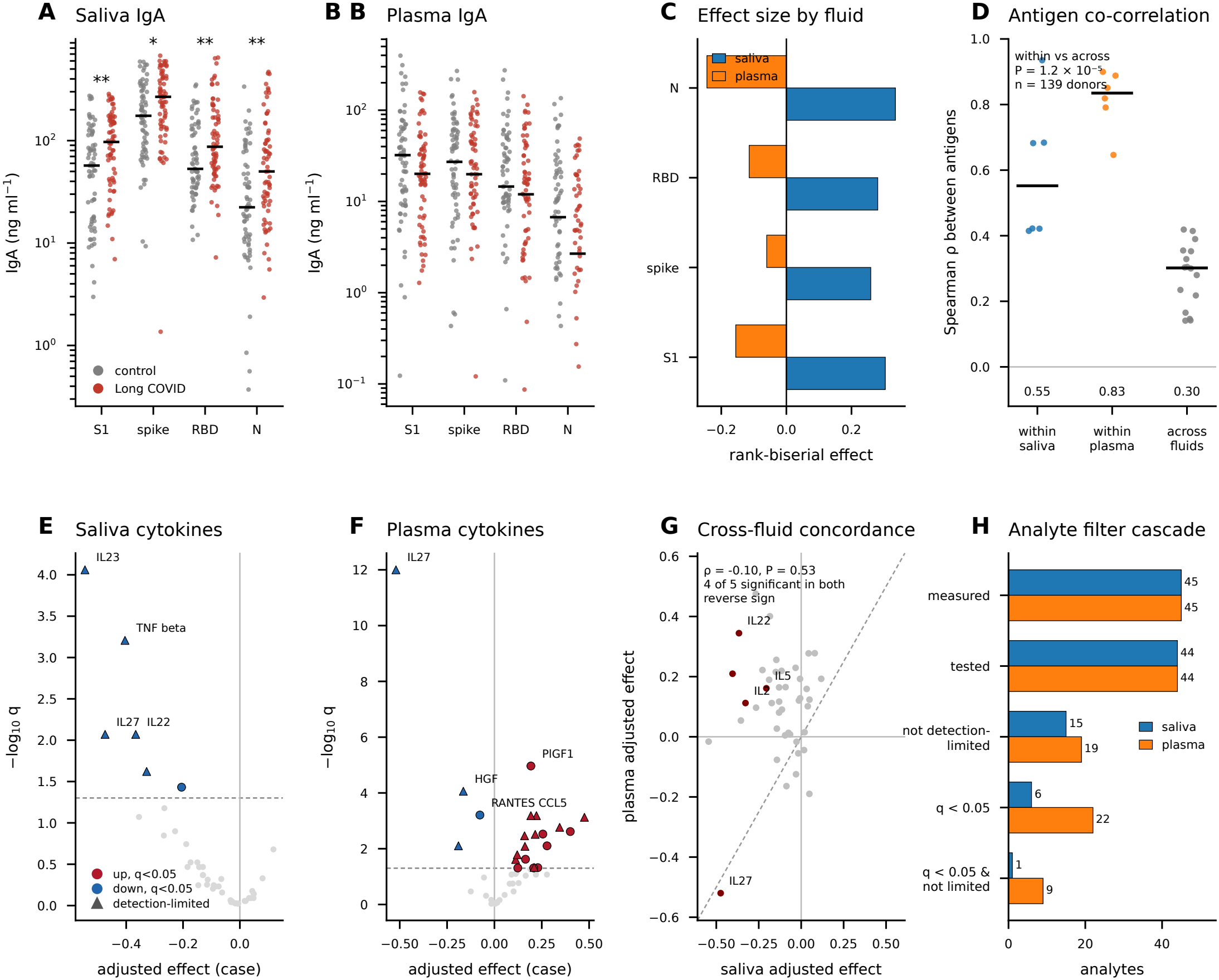
Salivary antibody and cytokine responses are compartment-restricted. a, Saliva IgA against four SARS-CoV-2 antigens by group. b, The same antigens in plasma; asterisks denote FDR q < 0.05 (*) and q < 0.01 (**). c, Rank-biserial effect sizes per antigen in both fluids. d, Distribution of Spearman correlations among antigens within saliva, within plasma, and across the two fluids. e, Volcano plot of 44 saliva cytokines, cases versus controls. f, The same panel in plasma; triangles mark analytes with at least 25% of values at a standard-curve limit, for which magnitude is not interpretable. g, Demographics-adjusted effect estimates in saliva against plasma for analytes measured in both fluids. h, Number of analytes retained at each successive analytical filter. N, nucleoprotein; RBD, receptor-binding domain. n = 139 saliva and 140 plasma samples; two analytes measured in controls only were excluded. Severity gradients for both assays are given in Fig. S7.

The antibody response in the oral mucosal compartment is uncoupled from the systemic. In the 139 donors with both fluids, correlations between IgA measurements within a fluid substantially exceeded correlations across fluids (median Spearman ρ = 0.55 within saliva and 0.84 within plasma, versus 0.30 across fluids; Mann–Whitney P = 1.2 × 10⁻⁵) (Fig. S7a). Salivary IgA is therefore not a filtrate of plasma IgA.

Saliva-to-plasma concentration ratios exceeded unity for every antigen and were consistently higher in cases: 4.8× versus 1.8× for S1, 13.4× versus 6.3× for spike trimer, 7.3× versus 3.6× for RBD and 18.7× versus 3.2× for nucleoprotein (Fig. 3b). Case-versus-control effects in the two fluids pointed in opposite directions for all four antigens (Fig. 3c).The degree of compartmentalization was itself graded by disease severity: the per-donor geometric-mean saliva/plasma ratio increased across control, mild, moderate and severe strata (Spearman ρ = 0.30, P = 3.3 × 10⁻⁴) (Fig. 3d). Mucosal antibody sequestration is thus not merely present in Long COVID but scales with how severely affected an individual is.

### Broadened coronavirus antibody reactivity in saliva

A nine-antigen coronavirus panel showed the same fluid asymmetry in a more pronounced form. In saliva, seven of nine antigens were elevated in cases, led by the endemic human coronaviruses CoV-229E (log₂ FC +1.76, r = 0.553, q = 1.7 × 10⁻⁷) and CoV-HKU1 (+1.06, r = 0.541, q = 1.7 × 10⁻⁷), followed by SARS-CoV-2 nucleocapsid (+1.10, r = 0.466, q = 6.3 × 10⁻⁶) and spike trimer (+1.01, q = 0.0070).

In plasma, four antigens were significant and all were reduced in cases: SARS-CoV-2 spike trimer (r = −0.698, q = 2.1 × 10⁻¹³), S1 (r = −0.5^21^), RBD (r = −0.444) and SARS-CoV-1 S1 (r = −0.266).That the largest-magnitude salivary signals are directed at endemic coronaviruses rather than SARS-CoV-2 is notable, and has precedent in acute disease. Antibody responses enriched for epitopes shared with endemic coronaviruses are associated with fatal acute COVID-1921, and seasonal-coronavirus-specific B cells with limited SARS-CoV-2 cross-reactivity dominate the IgG response in severe disease^22^. Endemic human coronaviruses circulate widely in adults, with seroprofiling confirming near-universal exposure and continued high transmission through the pandemic period^23–28^, so the relevant question is not whether these antibodies are present but why their salivary levels differ by disease state. Our data extend the pattern of broadened, partly off-target humoral reactivity into the chronic mucosal setting, consistent with elevated non-SARS-CoV-2 antibody responses reported in Long COVID blood^4^. The concurrent elevation of salivary anti-nucleocapsid antibody is notable given that anti-nucleocapsid trajectories distinguish post-COVID condition from recovery in blood^10^, and given evidence for persistence of SARS-CoV-2 components in tissue^9^. The reduction of plasma antibody with concurrent salivary elevation is the inverse of what a simple transudation model predicts, and suggests that the salivary response is locally generated. Mucosal IgA is generated and regulated independently of the systemic compartment through dedicated inductive tissue^29^ and effector programs^30,31^, and impaired mucosal IgA to SARS-CoV-2 in inborn errors of immunity demonstrates that the mucosal and systemic antibody responses can dissociate^32^.

### Cytokine profiles differ between fluids and are limited by assay design

A 45-plex cytokine panel identified 13 significant analytes in saliva and 30 in plasma before adjustment; in models including age, sex and BMI as covariates, five and 26 respectively remained significant (Fig. 3e,f). Saliva analytes were predominantly reduced in cases, plasma analytes predominantly elevated. Grouping the 44 analytes measured in each fluid by cytokine family shows that the direction is a property of the compartment rather than of any one family (Fig. S2). IL-27 was the strongest single analyte in plasma (adjusted β = −1.73, q = 4.4 × 10⁻¹⁷; ρ = −0.70 with severity), a cytokine whose plasma levels are unmodulated in chronic viral infection^33,34^, making its reduction here unlikely to be a generic chronic-illness effect. Salivary cytokine measurement is established but compartment-specific: salivary and serum concentrations of the same analyte frequently diverge^35^, consistent with the fluid independence we observe. Across the 44 analytes measured in both fluids, adjusted effects were uncorrelated between compartments (Spearman ρ = −0.09, P = 0.55), reproducing the fluid independence seen for antibodies.

An important design limitation constrains interpretation. Cases and controls were assayed on separate plates with separate standard curves, and out-of-range values were imputed to each plate’s own detection limit as part of routine instrument quality control. For 14 saliva and eight plasma analytes, ≥ 25% of values fall on a group-specific imputed limit (for example IL-23, 3.50 pg ml⁻¹ in cases versus 11.98 pg ml⁻¹ in controls, with 87% and 83% of each group at those values). Concentration comparisons of these analytes compare imputation constants rather than measurements. Re-analysed as detection frequency, with each group scored against its own limit, only three of 22 remain significant: IL-9 (+30.0 percentage points in cases, q = 0.0071) and TNF-β (+28.6 pp, q = 0.0071) in plasma, and IL-27 in saliva (−22.6 pp, q = 0.044) (Fig. S7d). These analytes are retained in the figures and marked throughout.

### Two opposing salivary protein programs define Long COVID

Data-independent-acquisition proteomics quantified 3,274 protein groups across 140 donors, of which 1,550 met a 60% coverage threshold. Because case status was correlated with mass-spectrometry acquisition order in this design (r = −0.857), all models include wet-lab processing batch — which was balanced across groups and orthogonal to run order — and per-run identification depth.

Under this model, 71 proteins differed by case status (q < 0.05), of which 52 also survived a sensitivity analysis restricted to high-quality runs. The split between directions is almost exactly even — 35 higher in Long COVID and 36 higher in controls (Fig. 4a) — and, critically, the two directions are not arbitrary collections. They partition into functionally coherent programs.

**Fig. 4.**
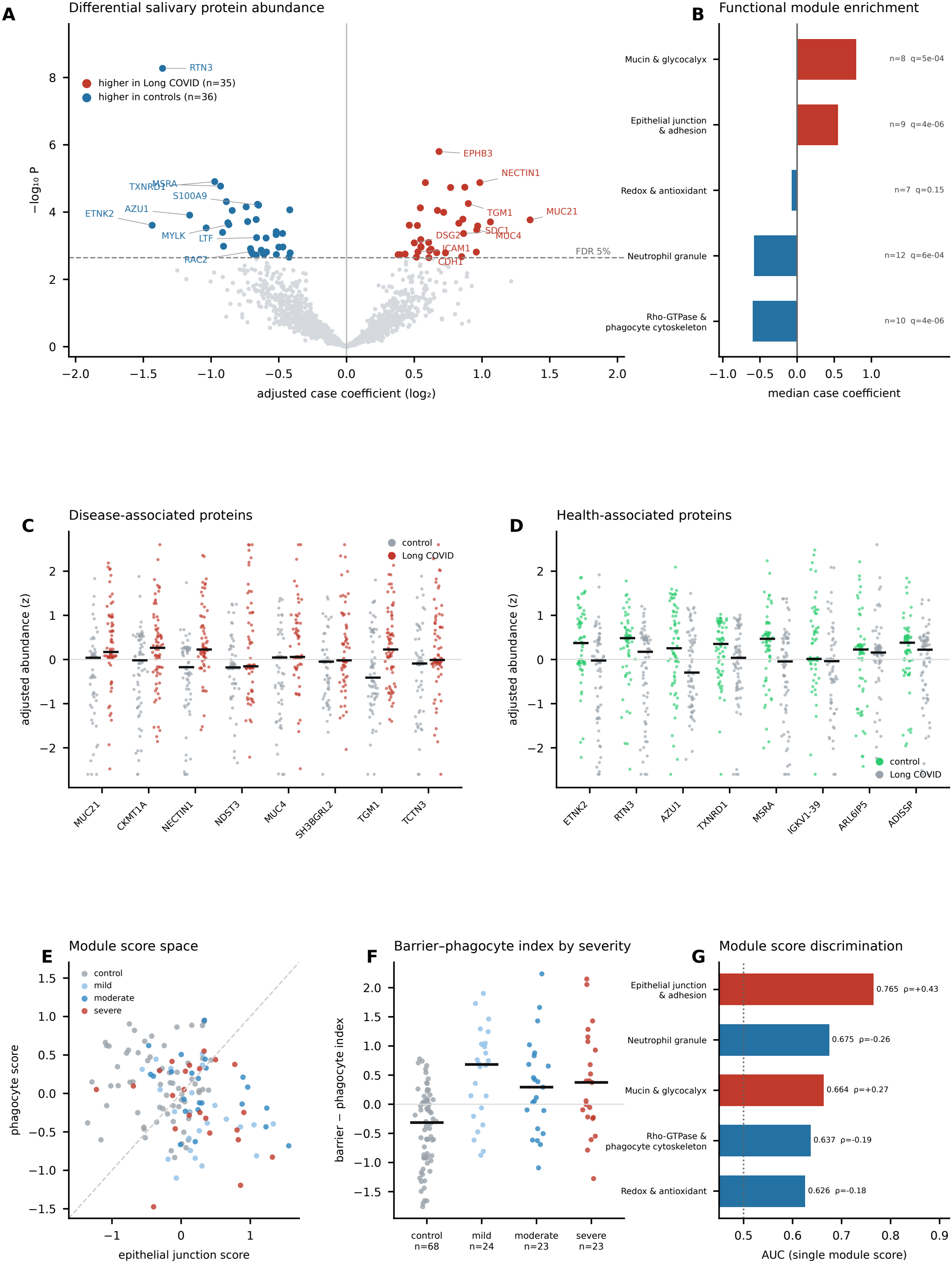
Two opposing salivary protein programs. a, Volcano plot of 1,196 protein groups passing coverage filters, adjusted for processing batch and identification depth. b, Effect estimates for the strongest proteins in each direction. c,d, Abundance of representative disease-elevated and health-elevated proteins. e, Module scores for the six protein programs by group. f, Barrier-minus-phagocyte index by severity stratum. n = 137 donors passing proteomic quality control.

Proteins elevated in Long COVID are epithelial and glycocalyx constituents. The strongest are the membrane mucins MUC21 (β = +1.36, q = 0.012) and MUC4 (+0.96, q = 0.016), the proteoglycan SDC1 (syndecan-1, +0.86, q = 0.018), and a set of junctional and adhesion molecules — NECTIN1 (+0.98, q = 0.0036), CDH1 (E-cadherin, +0.52), DSG2 (desmoglein-2, +0.50), ICAM1 (+0.53), LAMC1 (+0.46), PCDH1 (+0.55) — together with the cornified-envelope cross-linker TGM1 (+0.90) and the ephrin receptors EPHB3 (+0.68, q = 0.0012) and EPHB4 (+0.72). Protein–protein interaction analysis (STRING v12.0, confidence ≥ 0.4) shows these are physically connected rather than independent hits, with CDH1 the principal hub (degree 8) and the highest-confidence edges linking CDH1–NECTIN1 (0.939) and MUC21–MUC4 (0.885).

Proteins retained in controls are phagocyte and neutrophil-granule constituents. These include the Rho-family GTPases RAC1 (β = −0.52), RAC2 (−0.70) and RHOG (−0.61) with their regulator ARHGDIA (−0.59) and GAP ARHGAP4 (−0.74); the vesicle-trafficking proteins RAB5A, RAB27A and APPL1; the leukocyte sialomucin SPN (CD43, −0.69); and the granule proteins AZU1 (azurocidin, −1.16, q = 0.010), LTF (lactoferrin, −0.66) and S100A9 (−0.65). This set forms its own interaction module with RAC1 as hub (degree 5) and near-maximal-confidence edges APPL1–RAB5A (0.999) and ARHGDIA–RAC1 (0.994).

Because three of these modules were assembled from the significant proteins themselves — every member of the epithelial, mucin and Rho-GTPase sets is individually significant — a competitive test of those sets against the remaining proteome is circular by construction, and we report their median coefficients as descriptive of a functionally coherent group rather than as evidence of enrichment: epithelial junction and adhesion (n = 9, median β = +0.55), mucin and glycocalyx (n = 8, +0.80), Rho-GTPase and phagocyte cytoskeleton (n = 10, −0.60).

Two tests avoid that circularity. First, the neutrophil-granule module contains eight members that were defined a priori and were not selected on significance (BPI, CAMP, CTSG, ELANE, LCN2, MPO, RNASE2, S100A12). All eight are lower in Long COVID, with a median 1.44-fold reduction against a proteome median of 1.03-fold (P = 0.0018, Fig. 4b); five are individually significant (S100A12, 2.0-fold lower; RNASE2, 1.7; MPO, 1.5; CAMP, 1.5; BPI, 1.4) and three are small and non-significant alone (CTSG, ELANE, LCN2), so the evidence rests on the consistency of direction rather than the magnitude of any single protein. Second, we rebuilt the phagocyte module a priori from gene family membership — Rho-family GTPases and their regulators, RAB vesicle-trafficking proteins, the actin-related ARPC and ACTR complexes, coronins and the NADPH-oxidase subunits — yielding 45 members not chosen on significance. Of these 45, 35 are lower in Long COVID (78%; binomial P = 2 × 10⁻⁴), with a median β of −0.18 against −0.04 for the rest of the proteome (P = 0.011). The largest individual granule reductions — AZU1 (azurocidin, 2.2-fold lower, q = 0.010), LTF (lactoferrin, 1.6-fold, q = 0.023) and S100A9 (1.6-fold, q = 0.008) — are reported as per-protein findings, since these proteins entered the module by virtue of being significant. One granule constituent runs counter to the program: DNASE1 is 1.5-fold higher in Long COVID (q = 0.030). A redox module comprising the NADPH-oxidase-associated antioxidant proteins was not significant (n = 7, q = 0.15).

Expressed as per-donor scores on the adjusted scale, the epithelial module discriminates Long COVID at AUC 0.809 and correlates with severity (Spearman ρ = 0.50, P = 5 × 10⁻¹⁰); the phagocyte module runs in the opposite direction (AUC 0.677, ρ = −0.27) (Fig. 4e). The two module scores are negatively correlated across donors (ρ = −0.31, P = 2.4 × 10⁻⁴), describing a reciprocal axis rather than two independent shifts (Fig. 4e). Their difference — a barrier-minus-phagocyte index — discriminates at AUC 0.804 and rises monotonically across severity strata (ρ = 0.48, P = 3.6 × 10⁻⁹) (Fig. 4f).

The two programs also occupy different strata of the salivary proteome. Ranking the 1,549 analysed proteins by mean intensity spans 5.8 orders of magnitude, and the reduced and elevated programs separate along that axis: neutrophil-granule proteins sit at a median rank of 203 and phagocyte proteins at 720, against 1331 for mucin and 1372 for epithelial-junction proteins (Mann–Whitney P = 2.5 × 10⁻⁴; Fig. 5a,b). What is lost in Long COVID are abundant secreted defence proteins; what is gained are trace membrane and glycoprotein species, the elevated set being enriched for glycoprotein (23 of 32, 2.5-fold, q = 1.2 × 10⁻⁵) and membrane annotation (24 of 32, 1.8-fold, q = 0.0012; Fig. 5e). Considered individually the differentially abundant proteins are not systematically more or less abundant than the analysed background (P = 0.22) and together carry 2.1% of total signal, so the separation is a property of the programs rather than of the significant proteins alone. Per-protein effect sizes and the co-abundance structure among the significant set are given in Fig. 5c,d. The five saliva proteins reported as elevated in our earlier convalescent cohort were all measured and tested here, and none replicates (q = 0.24–0.73); four of the five point in the opposite direction, so the chronic-phase salivary proteome is not a continuation of the convalescent one (Fig. S3).

**Fig. 5.**
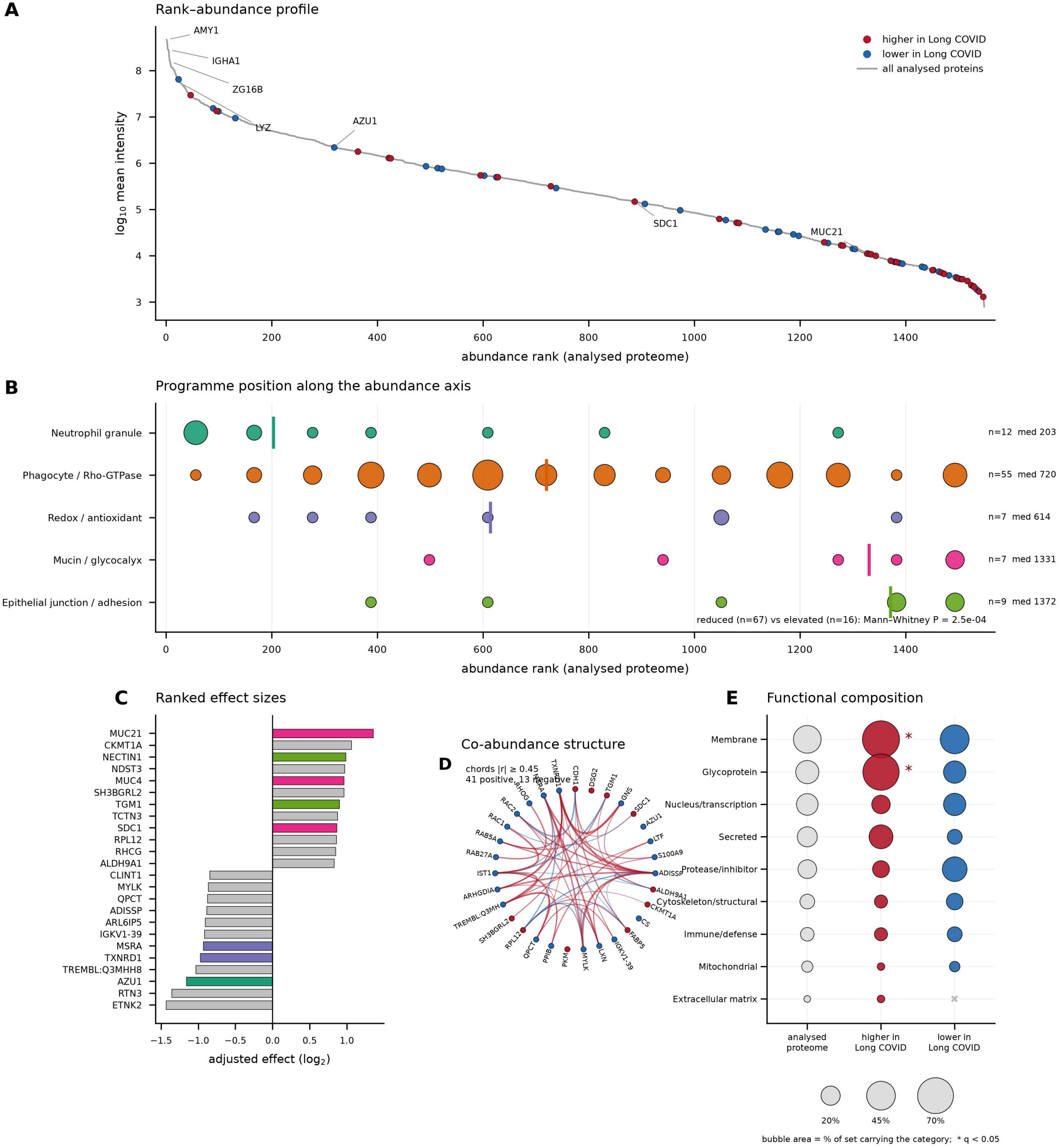
The salivary proteome landscape and the abundance position of the two programs. a, The 1,549 analysed protein groups ranked by mean intensity across 140 donors, spanning 5.8 orders of magnitude; filled circles mark the differentially abundant proteins, coloured by direction, and landmark salivary proteins are labeled. b, Position of each functional program along the same abundance axis; bubble area is the number of program members per rank bin and the vertical rule marks each program’s median rank. Neutrophil-granule proteins sit at median rank 203 and phagocyte proteins at 720, against 1331 for mucin and 1372 for epithelial-junction proteins (Mann–Whitney P = 2.5 × 10⁻⁴). c, Ranked effect sizes for the most strongly changed proteins in each direction, coloured by program. d, Co-abundance structure among the differentially abundant proteins, arranged by program; chords are drawn at absolute correlation of at least 0.45. e, Functional-category composition of the elevated and reduced sets, tested against the analysed proteome by hypergeometric enrichment; the elevated set is enriched for glycoprotein (23 of 32, 2.5-fold, q = 1.2 × 10⁻⁵) and membrane (24 of 32, 1.8-fold, q = 0.0012) annotation, while no category is enriched in the reduced set after correction. Ranking and position are restricted to proteins passing the 70% detection filter, which is strongly abundance-dependent, so program positions are comparable to one another but not to the full detected proteome.

The biological reading is that the Long COVID oral mucosa shows a shift away from a phagocyte-rich, granule-protein-secreting state toward an epithelial-remodelling, mucin- and adhesion-protein-shedding state. Stated as the claim the data support, this is a compartment-specific deficit of innate antimicrobial and phagocyte effector proteins in saliva, alongside an intact-to-elevated humoral response in the same fluid — a local innate effector depletion rather than systemic immunosuppression. The distinction matters because the adaptive arm measured in the same specimens runs in the opposite direction: salivary IgA is elevated against all four SARS-CoV-2 antigens and seven of nine coronavirus antigens in the 11-plex.

The humoral and innate-effector responses are also reciprocally related, and only in disease. Within cases, a donor’s salivary antibody score is inversely correlated with their neutrophil-granule module score (Spearman ρ = −0.36, P = 0.003); within controls the two are independent (ρ = +0.06, P = 0.67). An elevated humoral response coexisting with a depleted innate effector program, coupled to one another only among the affected, is the most specific immunological statement these data support. Each component of that interpretation has independent support. SDC1 (syndecan-1) is the canonical soluble marker of glycocalyx shedding. Its release marks endothelial activation and barrier injury across diverse conditions^36,37^, is elevated in multisystem inflammatory syndrome in children following SARS-CoV-239, and has been proposed as a clinical biomarker in critical illness^38^. Its elevation in Long COVID saliva places the same process at the oral mucosa.

Junctional proteins in the fluid phase indicate turnover, not abundance. Desmoglein-2 ectodomain shedding is directly induced by inflammation and compromises the mucosal barrier^39^, providing a mechanistic precedent for the elevated soluble DSG2 seen here. Soluble ICAM-1 is an established index of endothelial and epithelial activation^40^. Elevated soluble CDH1, DSG2, ICAM1 and LAMC1 are therefore consistent with a barrier being remodelled and shed rather than with increased barrier integrity.

Reduced granule proteins indicate diminished, not heightened, phagocyte activity. AZU1 (azurocidin, also known as heparin-binding protein) is a primary-granule protein whose elevation marks acute neutrophil activation in ARDS and sepsis^41,42^; salivary azurocidin rises in periodontal disease^43,44^, and azurocidin signalling requires TGF-β receptor type 236. Its reduction here is therefore the opposite of an acute inflammatory reading. Lactoferrin is a major secondary-granule antimicrobial in saliva whose levels are routinely quantified in oral fluid and track inflammatory state^45,46^, and S100A9 is an alarmin released by activated myeloid cells^47^. All three are reduced.

The Rho-GTPase module explains the mechanism. RAC2 is a hematopoietic-restricted Rho GTPase required for neutrophil chemotaxis, superoxide generation and degranulation; loss-of-function variants cause a phagocyte immunodeficiency with impaired migration and killing^48–52^, and Rac2-deficient macrophages show selective defects in superoxide production and phagocytosis^53,54^; neutrophils direct intracellular granule trafficking through a Rac/Cdc42-dependent pathway^55^. RAB27A governs granule exocytosis and is required for neutrophil chemotaxis and recruitment^56,57^. Coordinate reduction of RAC1, RAC2, RHOG, ARHGDIA, ARHGAP4, RAB5A and RAB27A therefore describes reduced capacity for the very processes — migration, phagocytosis, degranulation — whose products (AZU1, LTF, S100A9) are also reduced. The two health-associated modules are mechanistically consistent with one another, which is stronger evidence than either alone.

Severity behaved differently from case status at the individual-protein level. Modelled on the ordinal scale, case effect and severity slope were strongly correlated (ρ = 0.87) — but this is largely tautological, since controls anchor the scale at zero. Modelled within cases only, no single protein tracked severity: 72 reached P < 0.05 against 78 expected by chance, none survived correction, and the P-value distribution was flat. Severity is legible at the module level, where the barrier-minus-phagocyte index grades across strata, but not at the level of any individual protein — an argument for reporting module scores rather than single analytes.

Three pre-specified pathways drawn from our convalescent work — IgA pathogenicity, S100/calcium binding and neutrophil NETosis — were tested as a side analysis. All three trended lower in cases, and none reached significance after correction (q = 0.89, 0.26 and 0.23 respectively). Individual members were significant, including AZU1, but in the direction opposite to the founding hypothesis. The neutrophil-granule elevation seen in convalescence^18^ is absent, and in fact reversed, in chronic disease.

### The convalescent signature does not persist into chronic Long COVID

We tested this directly against the published convalescent dataset. Of nine proteins reported as differentially expressed in Jang et al., seven were measured here; none was significant, and four of the five saliva proteins pointed in the opposite direction (moesin β = −0.14 versus published fold change +2.62; alpha-actin-1 −0.23 versus +2.45; serpin B13 −0.21 versus +2.29; nuclear transport factor 2 −0.17 versus +2.25) (Fig. S3). Sampling timeframes differ substantially — 20–90 days after symptom resolution versus years into chronic disease — and the convalescent study was small (n ≈ 8 saliva). The most parsimonious reading is that the convalescent inflammatory signature reflects resolving acute-phase biology that does not carry forward.

### Host–microbe associations are reorganized at the mucosal interface

The preceding sections establish both halves of the oral interface independently: a modestly altered microbial community and two opposing host protein programs. We next asked whether the relationship between them is preserved in Long COVID, testing all 12 genera against all six protein modules in the 128 donors with both layers. Global coupling strength was not reduced. Mean absolute genus–module correlation was essentially identical between groups (0.115 in controls versus 0.120 in Long COVID), and equal-n subsampling with a permutation null found no significant difference in microbiome–cytokine or microbiome–protein coupling magnitude (P = 0.39 and P = 0.67; Supplementary Table 13). The interface is not globally decoupled. The two coupling maps drawn on identical node positions are shown in Fig. S6.

What changed was its organization. Six genus–module edges differed between groups at P < 0.05, and all six reversed the sign of the correlation rather than simply weakening (Fig. 6c). Five of the six had larger absolute correlation in controls. One edge survived FDR correction both within controls and for the between-group difference: the association between *Streptococcus* and the calcium-binding S100 program, which ran from r = −0.53 in controls (q = 0.001) to r = +0.18 in Long COVID (q = 0.58), difference q = 0.001 (Fig. 6a,b,d).

**Fig. 6.**
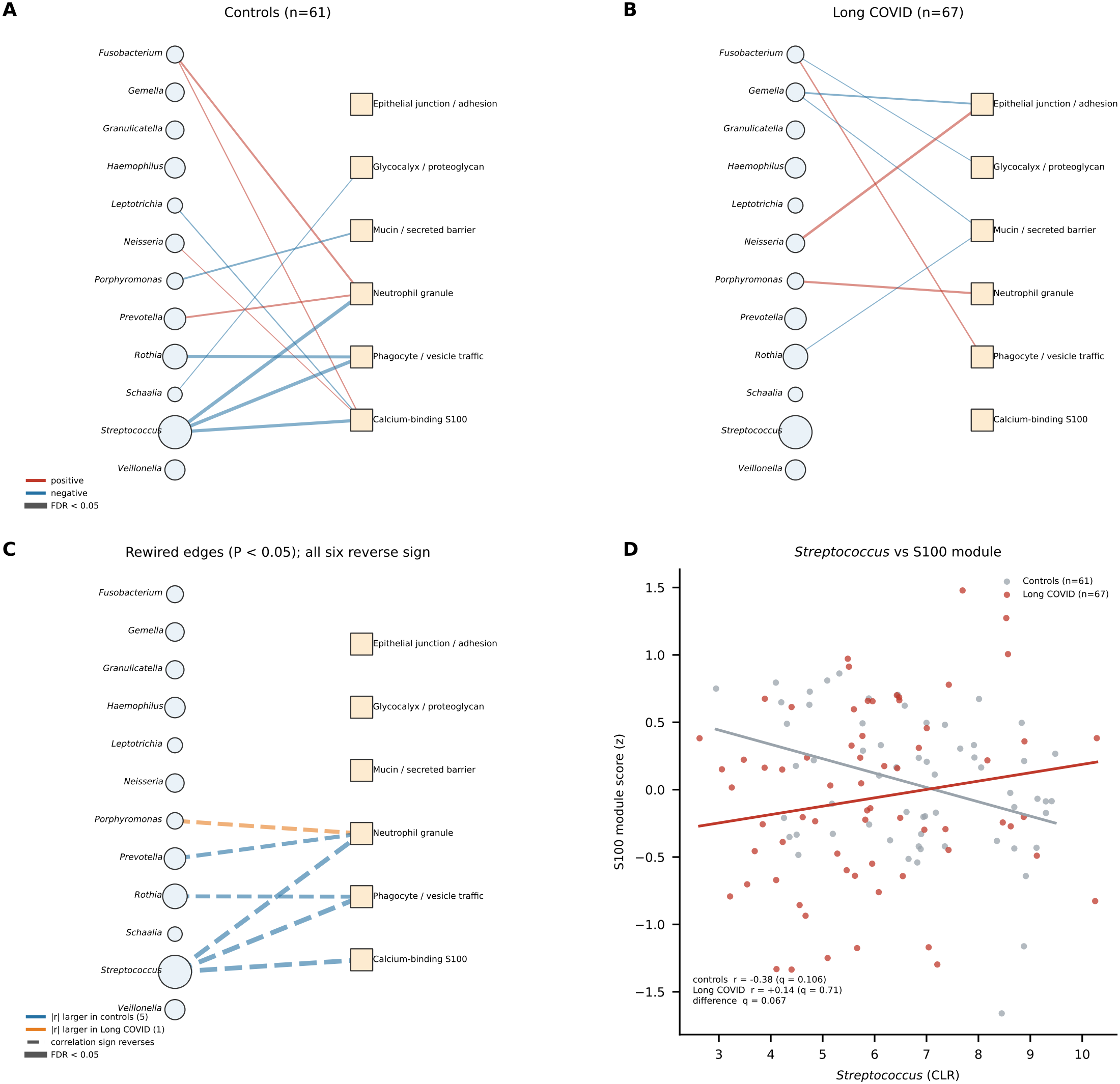
Host–microbe associations are reorganized at the mucosal interface. a, Bipartite network of genus-level abundances (circles, sized by mean relative abundance) against host protein module scores (squares) in controls. Edge colour denotes the sign of the Pearson correlation; thickness scales with magnitude; emphasized edges are FDR q < 0.05. Only edges with |r| ≥ 0.20 are drawn. b, The same network in Long COVID. c, Edges differing between groups at P < 0.05, coloured by which group shows the larger absolute correlation; dashed edges reverse the sign of the correlation. d, *Streptococcus* abundance against the calcium-binding S100 module score, by group, with ordinary-least-squares fits. n = 128 donors with both microbiome and proteomic data (67 Long COVID, 61 control). Proteins are residualized on acquisition order, its square, identification depth and processing batch before correlation.

The direction is interpretable. In health, greater abundance of the dominant oral commensal accompanies lower salivary alarmin signal — the relationship expected of a tolerated community. In Long COVID that relationship is absent, and the same organism tracks weakly with alarmin instead. *Streptococcus* is a hub in the control network, carrying strong negative edges to S100, neutrophil-granule and phagocyte-trafficking modules; those edges are absent in disease (Fig. 6a,b).

Two constraints bound this result. Only 1 of 72 edges survives FDR correction, so the *Streptococcus*–S100 axis is the claim and the remaining five reversals are supporting context. And genus-level co-abundance networks show the same pattern more weakly — 14 edges in controls versus 10 in Long COVID, with one pair (*Leptotrichia*–*Streptococcus*, r = +0.49 to −0.09, q = 0.027) differentially rewired, but the apparent network fragmentation does not survive a permutation null (P = 0.53; Fig. S1). Host–microbe reorganization is legible; microbe–microbe reorganization, at this sample size, is not.

Consistent with an interface-level phenomenon rather than a microbial one, microbial features were the least informative single modality for classification. Sample-specific perturbation networks built with the same framework used previously in acute COVID-19^58^ reached a nested cross-validated AUC of 0.619, below plain centered log-ratio abundance (0.682) and well below the antibody panel (0.858; Supplementary Table 15). In acute infection microbial perturbation networks were the most informative modality^58^; in chronic disease they are the least. This is a point in favor of the features the panel does use: the salivary microbial community varies substantially within an individual over the course of a day and with eating^76^, so a diagnostic resting on community composition would be vulnerable to collection timing in a way that antibody and protein measurements are not.

### A saliva biomarker panel for Long COVID

We combined the discriminative and confound-free measurements into a single classifier (Fig. 7). Feature selection was constrained by two design problems established above: plasma cytokines separate groups perfectly (AUC 1.000) but are plate-confounded, and unadjusted proteomics classifies at AUC 0.865 while acquisition order alone classifies at AUC 0.995 (Supplementary Table 6).

**Fig. 7.**
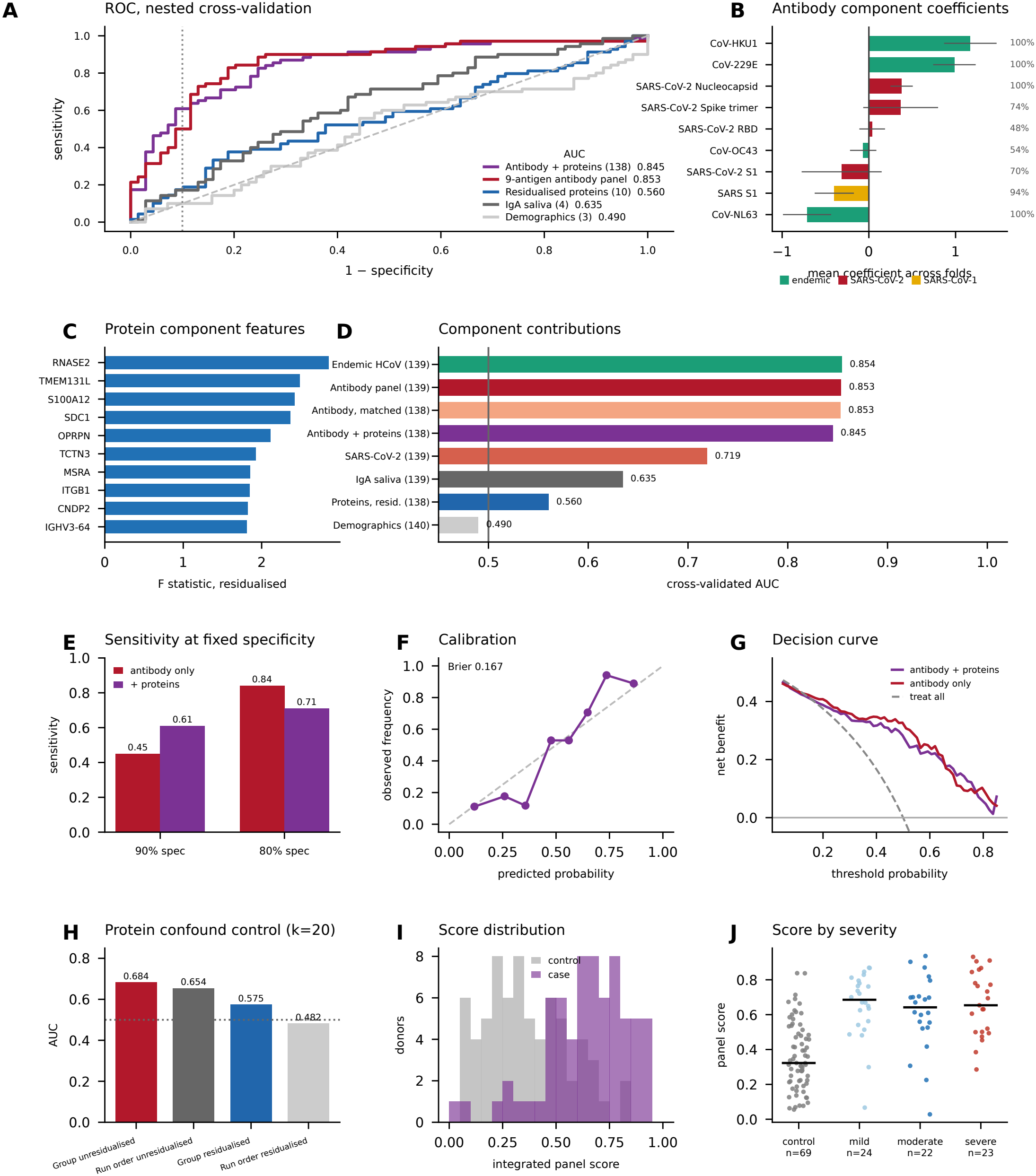
An integrated saliva biomarker panel. a, Receiver-operating-characteristic curves for the nine-antigen antibody panel, the barrier–phagocyte protein axis, and their combination, from nested cross-validation. b, Elastic-net coefficients with selection frequency across outer folds. c, Calibration curve. d, Cross-validated AUC by feature block, with the donor count for each block; the bracket marks the like-for-like comparison on the 137 donors with both data types. e, Sensitivity at fixed 90% and 80% specificity. f, Decision-curve analysis. g, Precision–recall curve. h, Negative-control arms establishing that residualized proteins no longer predict acquisition-queue position. i, Distribution of the integrated score by group. j, Integrated score by severity stratum. The antibody panel achieves AUC 0.858 (95% CI 0.790–0.917) on 139 donors; the integrated panel achieves 0.851 on the 137 donors with both data types, with sensitivity at 90% specificity rising from 0.49 to 0.70. These are different donor sets, not a before-and-after pair.

To include proteins without importing the confound, each protein was residualized on acquisition order, order squared, identification depth and processing batch, with the technical model fitted inside each training fold and applied to the held-out fold. A two-arm negative control confirms this worked: using an identical pipeline, protein data predicted acquisition-order half at AUC 0.723 before residualization and 0.574 after, and predicted case status at AUC 0.741 before and 0.536 after (Fig. 7h). Residualization therefore removes most of the queue-associated variance, and with it most of the apparent protein signal.

The final panel comprises nine salivary coronavirus antigen responses and ten residualized salivary proteins. Under nested cross-validation with penalty selection inside each training partition, the antibody component achieved AUC 0.858 (95% bootstrap CI 0.790–0.917) on the 139 donors with antibody data. Permuting case labels gave a null AUC of 0.516 (95th percentile 0.617).

On the 137 donors with both data types, the like-for-like comparison shows that adding proteins increased AUC modestly and non-significantly, from 0.841 to 0.851 (paired bootstrap ΔAUC +0.009, 95% CI −0.013 to 0.035), while improving the operating region relevant to a triage test: sensitivity at 90% specificity rose from 0.49 to 0.70 (Fig. 7e). The selected proteins are biologically coherent — RNASE2 (eosinophil-derived neurotoxin), S100A12, SDC1 (syndecan-1, a marker of glycocalyx shedding), OPRPN, MSRA and ITGB1 — spanning innate-immune and epithelial-barrier functions.

Within the antibody component, endemic coronavirus antigens outperformed SARS-CoV-2 antigens as a block (AUC 0.854 versus 0.733; paired bootstrap ΔAUC 0.120, 95% CI 0.032–0.213), although SARS-CoV-2 nucleocapsid was retained in 100% of folds and was the third-strongest single feature (AUC 0.733). The panel carries mixed signs — CoV-HKU1, CoV-229E, nucleocapsid and spike trimer positive; CoV-NL63, SARS-CoV-1 S1 and SARS-CoV-2 S1 negative — describing a reshaped repertoire rather than uniform elevation (Fig. 7b).

Demographics alone classified at AUC 0.519, confirming the panel is not an age, sex or BMI proxy. The integrated score correlated with severity (ρ = 0.57, P = 4.3 × 10⁻¹³) (Fig. 7j). The model family made no material difference. Across seven families — from penalized logistic regression to gradient boosting, random forests and a neural network — the full spread of cross-validated AUC was 0.030 while fold-to-fold variation was 0.071, i.e. 2.^4^-fold larger (Fig. 7, Supplementary Table 5). At this sample size the problem is signal-limited, not model-limited; we therefore report a penalized linear model, consistent with the parsimonious regression and LASSO approaches used in comparably sized immune-profiling studies4.

### Antibody and protein axes carry complementary information

The antibody and protein findings are not two views of the same variable. The salivary antibody responses correlate weakly with the epithelial module across all donors (ρ = 0.26 to 0.30 for CoV-229E, CoV-HKU1 and SARS-CoV-2 nucleocapsid, P ≤ 0.0022), but within cases the correlation disappears entirely (ρ = −0.15 to +0.06, all P ≥ 0.23) (Fig. 7d). The whole-cohort association is therefore driven by both axes separating cases from controls, not by a shared mechanism operating within disease.

That independence is what makes them additive. Combining the antibody panel score with the barrier-minus-phagocyte index — the latter rebuilt inside each cross-validation fold, so module membership is never chosen with knowledge of held-out donors — gives AUC 0.892, against 0.850 for antibodies alone and 0.790 for the protein axis alone (Fig. 7a,e). The gain is ΔAUC +0.041 (95% bootstrap CI −0.001 to 0.087, P(Δ>0) = 0.97). The effect on the clinically relevant operating point is larger: sensitivity at 90% specificity rises from 0.54 to 0.79 (Fig. 7c).

Rebuilding module membership within folds costs little — AUC falls from 0.799 to 0.788 relative to membership chosen on all data — confirming that the modules are largely defined by their *a priori* functional categories rather than by this dataset’s hit list.

### Hierarchical multimodal feature selection recovers a microbial contribution

The panel above was built from the two confound-free host layers. To ask what each measured modality contributes when all are offered simultaneously, we assembled a six-modality feature space on the 128 donors with complete data — genus abundances, sample-specific perturbation edges, the 11-plex antibody panel, IgA ELISA, saliva cytokines and protein module scores — and applied hierarchical feature selection with two submodels: disease status (y1) and severity within cases (y2), following the design used previously for acute COVID-19 severity^58^. Modalities differed markedly in internal structure. The first principal component explained 70% of variance for saliva cytokines and 68% for IgA, but only 23% for genus abundance and 9% for perturbation edges (Fig. S4a) — the microbial blocks are high-dimensional and weakly correlated rather than dominated by a single axis.

An initial sweep reached 98% accuracy for y1, driven by 13 detection-limit-flagged saliva cytokines with single-feature AUCs up to 0.905; these are the plate-confounded analytes identified above, and removing all 29 such analytes reduced the strongest single feature to AUC 0.785. On the resulting confound-free space, nested cross-validation with Clairvoyance^59^ selection inside each training fold gave AUC 0.865 for y1 (Fig. S4d). On the same 128 donors the nine-antigen antibody panel alone gave 0.848, so offering twelve times as many features across six modalities improved discrimination by 0.017 (95% CI −0.049 to +0.084) — no better than the parsimonious panel.

The microbial contribution is nonetheless substantial in feature-selection terms. Across nested folds, microbial features accounted for 39% of all selections in y1 (19% abundance, 20% perturbation edges) and 51% in y2, where genus abundance was the single most-used modality at 29% (Fig. S4c). At the y2 sweep optimum the retained features were exclusively microbial — *Gemella*, *Granulicatella* and *Porphyromonas*. Microbial abundance therefore carries severity-relevant information that the antibody and protein layers do not. That information is not sufficient to predict severity. Nested AUC for y2 was 0.402, which lies within a permutation null of 0.502 ± 0.074 (P = 0.18) at n = 67 with a 43:24 class split (Fig. S4e,f). Refitting the same five-modality feature space as a sample-specific perturbation network, and taking the logistic-regression coefficients as edge weights, gave a 30-edge network over 24 nodes in which 18 of the 30 edges are cross-modal; the microbiome contributes 9 edges of which 8 are cross-modal, so its predictive contribution is carried almost entirely by coupling to host measurements rather than by microbe–microbe structure (Fig. S5a). Fold-internal AUC was 0.885, against 0.945 when per-modality selection and the perturbation reference were fitted on all donors, and the severity submodel again showed no usable signal under a pipeline-rebuilt null (Fig. S5b). Severity within cases is not predictable from any combination of these modalities at this sample size — consistent with the per-analyte severity analyses, where individual proteins showed a flat P-value distribution within cases. Perturbation edges were selected frequently but retained at no sweep optimum for either submodel (Fig. S4b), reinforcing that inferred microbial interactions add nothing over abundance in chronic disease.

## Discussion

Long COVID has been studied predominantly in blood, and predominantly one analyte class at a time. By profiling four molecular layers in matched saliva and plasma from the same donors, we can ask a question that those designs cannot: whether the mucosal host–microbe interface itself is altered in chronic post-viral disease. Four findings follow.

Host–microbe associations are reorganized rather than abolished. Neither the microbial community nor the host proteome is grossly disrupted — the community shift explains 4% of compositional variance, and global cross-layer coupling strength is unchanged. What changes is the sign of specific associations. Every rewired genus–protein edge reversed direction, and the *Streptococcus*–S100 axis inverted from a strong negative relationship in health to a weak positive one in disease. A negative association between the dominant commensal and salivary alarmins is what one expects of a tolerated community; its loss is a plausible signature of failed mucosal tolerance rather than of dysbiosis in the conventional abundance sense. This distinction matters for interpretation: compositional studies would score this cohort as near-normal.

The *Fusobacterium* signal is one of carriage rather than of load, and that distinction constrains how it should be read. More patients than controls carry the genus (31.7% versus 56.7%, q = 0.030), but among carriers its relative abundance does not differ (q = 0.27), and at species level *Fusobacterium* nucleatum shows the same directional shift (23.4% versus 44.1%) without surviving correction across 115 taxa (q = 0.48). A presence–absence difference with no abundance difference is what colonization of a niche that was previously unoccupied looks like, rather than expansion of an established population. The exploratory cytokine analysis is consistent with that reading: in controls *Fusobacterium* is weakly or negatively associated with salivary chemokines, and in cases those associations become positive, as though the organism is present in a mucosa that responds to it. We emphasize that none of the cytokine associations survives correction and that the comparison was generated after inspecting the prevalence result. Two alternatives cannot be separated with these data. *Fusobacterium* is a periodontal organism, and the cohort carries no periodontal, dental, oral-hygiene or smoking covariate, so differential oral health remains a sufficient explanation for the carriage difference on its own. Equally, the salivary microbial community varies diurnally and with eating^76^, and collection time was not standardized. Resolving this requires a periodontal examination and timed collection, which we have specified for the validation cohort rather than inferring here.

The closest precedent for a *Fusobacterium* association with human disease is colorectal carcinoma, and it is instructive both for what it supports and for what it demands. Two 2012 studies independently reported enrichment of *Fusobacterium* in colorectal tumors^77,78^, and the association has since been supported by mechanism: the FadA adhesin modulates E-cadherin/β-catenin signaling in colonic epithelium^79^, and the Fap2 protein engages the inhibitory receptor TIGIT to protect tumors from natural killer cell attack^80^. *Fusobacterium* also persists in hepatic metastases, indicating that the organism travels with the disease rather than simply marking its site^81^. That literature makes an oral *Fusobacterium* signal in a post-infectious inflammatory condition plausible rather than incidental, and it supplies a mechanistic vocabulary — adhesin-mediated epithelial engagement and local immune modulation — that is directly relevant to a mucosa in which we observe junctional protein shedding and reduced phagocyte effectors. Three features of that work also mark what our data do not yet establish. The colorectal association rests on differential abundance, whereas ours rests on carriage with no abundance difference; it was established within subjects by comparing tumor to adjacent normal tissue, a design that removes host-level confounders that our between-person comparison cannot; and it was accompanied by isolation of an invasive organism, where we have 16S profiles alone. We also tested the most direct bridge between the two halves of this study and did not find it: carriage of *Fusobacterium* was not associated with the neutrophil-granule, phagocyte, epithelial-junction or mucin module scores at any scope, with no comparison surviving correction (Supplementary Table 16), and the nominally strongest cell ran in the opposite direction to a carriage-drives-depletion model. We therefore report the carriage difference as a finding that merits targeted follow-up — quantitative PCR, periodontal assessment and testing against host response in a powered cohort — rather than as evidence of a *Fusobacterium*-driven mechanism in Long COVID.

The same framework gives the opposite answer in acute and chronic disease. Applying the sample-specific perturbation-network and feature-selection pipeline that identified microbial perturbation as the most informative modality in acute COVID-19 severity^58^, and far below host antibody or protein features. Offering all six modalities simultaneously did not outperform the nine-antigen antibody panel (AUC 0.865 versus 0.848 on the same donors), even though microbial features accounted for 39% of selections. Microbial abundance was the most-used modality for severity, yet severity remained unpredictable at this sample size. Microbial network structure appears to carry information about acute respiratory illness (Kaul et al. 2020; Alqedari et al. 2024) that it does not carry about chronic post-viral disease, which argues against extrapolating acute-phase microbiome biomarkers into Long COVID.

The mucosal antibody compartment is regulated independently of the systemic one, and diverges further with disease severity. Salivary IgA and coronavirus antibody responses are elevated in Long COVID while their plasma counterparts are unchanged or reduced; within-fluid correlations exceed cross-fluid correlations three-fold; and the saliva-to-plasma ratio itself grades with severity. This has a practical corollary: studies that sample only blood will systematically miss this axis, and may report null or inverted results for analytes that are informative in saliva. The same independence held for cytokines, where adjusted effects in the two fluids were uncorrelated.

The convalescent inflammatory signature does not persist. Neither the published convalescent proteins nor the pre-specified pathways derived from them replicated; where individual members were significant, they were reduced rather than elevated. This refines the founding hypothesis rather than confirming it. The chronic phase is characterized not by sustained neutrophil-granule elevation but by a reorganized antibody repertoire alongside reduced granule proteins and altered barrier markers — SDC1, ITGB1 and mucosal proteins feature in the panel. This aligns with barrier findings in other compartments: gastrointestinal barrier disruption is reported in post-COVID fatigue^11^, and altered microbial colonization along the alimentary tract accompanies Long COVID with gastrointestinal symptoms^12^. An altered barrier would also be expected to reshape the microbial community it supports, which offers a parsimonious account of why the host–microbe associations reorganize here while community composition itself shifts only modestly. It also aligns with the reframing of post-acute sequelae as impaired innate immune resolution rather than sustained activation^8^ — our reduced granule and Rho-GTPase proteins are what impaired resolution would look like at a mucosal surface.

Broadened coronavirus reactivity, not SARS-CoV-2-specific reactivity, dominates the salivary signature. The strongest single features are antibodies to endemic coronaviruses HKU1 and 229E. This parallels elevated non-SARS-CoV-2 antibody responses reported in Long COVID blood^4^ and endemic-coronavirus-enriched responses associated with severe acute disease^21^, and it is consistent with seasonal-coronavirus B cells dominating the humoral response in severe COVID-19^22^. Because endemic coronavirus exposure is near-universal in adults^23,24,27^, the finding concerns the magnitude and localization of a pre-existing repertoire rather than new sensitization. A further possibility is simple exposure frequency: endemic coronaviruses circulate continually, so participants will have encountered them repeatedly in the interval since SARS-CoV-2 infection, and if barrier function is compromised in Long COVID those re-exposures may more often establish subclinical infection and drive a larger mucosal response. Whether the broadened reactivity reflects imprinting of the mucosal B-cell repertoire, repeated endemic re-exposure, persistent antigen at the oral mucosa, or non-specific hypergammaglobulinemia cannot be resolved here and is the clearest experimental question arising from this work.

Our two-axis panel (AUC 0.89) sits below the AUC 0.95 reported for a symptom-based propensity score in a larger cohort^4^, which is expected: a molecular test that merely reproduced symptom questionnaires would add nothing. It compares favourably with protein panels adopted in other chronic diseases — five-protein algorithms for incident chronic kidney disease in type 2 diabetes^60^, large-scale multi-omic risk prediction for type 2 diabetes itself^61^, plasma proteomic separation of lupus flare from remission^62^, and salivary proteomic–metabolomic panels in COPD^14^ — and it is achieved from a non-invasively collected fluid. Within post-acute infection syndromes more broadly, circulating-proteome and extracellular-vesicle signatures have been described for ME/CFS^63–67^; whether any overlap with the salivary programs reported here is an open and testable question, and one that matters given how frequently Long COVID and ME/CFS are compared. The methodological caution from that literature is the same one we adopt: candidate biomarkers in post-acute infection syndromes are numerous and rarely replicated^3^.

The reciprocal protein axis reframes what the disease looks like at the oral mucosa. The founding hypothesis predicted a sustained innate-immune assault — neutrophil granule proteins, NETosis markers, S100 alarmins elevated in chronic disease. The data show the opposite: those proteins are reduced, together with the Rho-GTPase machinery that phagocytes require for migration, phagocytosis, and degranulation. What is elevated instead is epithelial: mucins, junctional adhesion molecules and glycocalyx components appearing in the fluid phase, which is the signature of a barrier being remodelled or shed rather than an immune compartment being activated.

Read together with the antibody findings, a coherent model emerges. Antibody responses accumulate locally and are sequestered from the systemic compartment, increasingly so with severity; meanwhile the epithelium that produces and maintains that compartment shows markers of turnover, and local phagocyte activity is diminished. Whether reduced phagocyte function is a cause of persistent mucosal antigen exposure or a consequence of chronic barrier remodelling cannot be resolved cross-sectionally, and is the central mechanistic question this work raises.

For therapeutics, this distinction matters directly. If the chronic phase were driven by sustained innate activation, anti-inflammatory or NET-targeting strategies would be rational. Our data do not support that framing at the oral mucosa. They point instead toward barrier integrity as the actionable axis, and toward caution about immunosuppressive approaches in a compartment where phagocyte markers are already reduced — a caution reinforced by the observation that genetic loss of RAC2 function produces exactly the phagocyte deficits our protein data describe, with clinical immunodeficiency as the consequence[49–52] (<https://paperpile.com/c/t5gjnR/8C5Z+WggR+t19Y+iqiw>).

The specific proteins are tractable as pharmacological readouts. Glycocalyx shedding is enzymatically mediated and is already used as a treatment-responsive endpoint in critical illness^38^, with interventions shown to modulate SDC1 release^68^. Desmoglein-2 shedding is inflammation-driven and reversible in model systems^39^. Salivary lactoferrin and azurocidin are established, measurable indices of local innate activity^43,45^ that could serve as pharmacodynamic markers in a trial. We frame these as hypotheses generated by the data, not validated targets: none has been tested as an intervention in Long COVID, and our design cannot establish causal direction.

For future diagnostics, the practical finding is that the two axes are complementary rather than redundant. A protein-only test would reach AUC 0.79; an antibody-only test 0.85; together 0.89. The operationally important gain is in sensitivity at a fixed 90% specificity, which rises from 0.54 for antibodies alone to 0.79 for the combined test — a 46% relative increase in cases detected at the specificity a triage assay would be held to, and a larger practical gain than the 0.04 difference in AUC suggests. Because the axes are uncorrelated within cases, each contributes information the other lacks — an antibody arm reflecting humoral compartmentalization, and a protein arm reflecting barrier state. A deployable assay would need only nine antigen measurements and a modest targeted protein panel, both from saliva, which is the format salivary diagnostics have already achieved in Sjögren’s syndrome^13^ and COPD^14^ and which is being extended by machine-learning methods^15^. Saliva’s practical advantages — self-collection, no phlebotomy, repeatable sampling — matter disproportionately for a condition whose cardinal symptom is post-exertional fatigue.

One caveat specific to this fluid: periodontal disease alters the same salivary analytes we measure^43,69^ and has itself been proposed to interact with Long COVID^70^. Oral health status was not recorded in this cohort and is a required covariate in any validation study.

Deep and graph-based multi-omic architectures were not pursued, because the sample size does not support them: benchmarking seven model families on identical folds showed a between-model spread smaller than fold-to-fold noise^71^. Flexible architectures become appropriate when a larger validation cohort is assembled. Several limitations bound these conclusions. The first concerns assay design, which we report explicitly so that it can be accounted for in interpretation. Case and control samples were assayed on separate plates for cytokines and acquired in group-ordered blocks for mass spectrometry. Plasma cytokines separate the groups perfectly, which we interpret as a plate signature rather than biology; they are excluded from the panel and shown with their confound marked. For proteomics, residualization on acquisition order removes the confound but necessarily also removes real biology aligned with it, so the protein contribution reported here is a lower bound. This is a general feature of case–control omics, and randomized plate layout with interleaved acquisition is the appropriate design response in future studies. Second, the study is cross-sectional; whether the panel predicts onset, tracks recovery or responds to therapy is untested. Third, the cohort is single-site, predominantly White (86–91%) and predominantly female (74–77%). The sex distribution is consistent with reported Long COVID epidemiology, whereas the ethnic composition reflects the recruiting region rather than the demographics of the condition; both limit generalizability. Fourth, the panel requires validation in an independent cohort with a pre-registered analysis plan; the performance reported here is internally cross-validated, not externally validated.

The immediate priority is a validation cohort with randomized plate assignment and interleaved acquisition, powered to test the locked 19-feature panel. With that design and a larger sample, the multi-omic integration approaches now standard in biomarker informatics — graph-based pathway models and deep multi-omics architectures — become appropriate; at the present sample size they would fit noise. A validated saliva test would be the first non-invasive molecular assay for a condition currently diagnosed only by exclusion.

## Methods

### Study design and participants

Participants were recruited to the Cardiff Long COVID cohort at Cardiff and Vale University Health Board. Long COVID was defined clinically by persistent symptoms following confirmed or clinically diagnosed SARS-CoV-2 infection. Matched saliva and plasma were collected from each participant. This analysis comprises the first shipment of 140 donors (70 cases, 70 controls). Cohort recruitment was approved by the Cardiff University School of Medicine Research Ethics Committee (SMREC reference 21/55; Chief Investigator Prof. D. A. Price), with the associated case study registered under IRAS 319799 and Cardiff University as sponsor. Saliva collection followed the Cardiff University phlebotomy and sampling standard operating procedure (2020-PhlebotomySOPDII_SCV2_v1.3). Assay work was performed at the J. Craig Venter Institute under JCVI protocol 2020-287 (“Detecting SARS-CoV-2 RNA and antibodies in human saliva”, Principal Investigator M. Freire). All participants gave written informed consent.

### Clinical instruments and severity index

Symptoms (34 binary items) and validated instruments — Fatigue Severity Scale, visual-analogue fatigue scale, Dyspnoea-12, Nijmegen questionnaire, PHQ-2, GAD-2 and EQ-5D — were recorded at sampling. Because clinical instruments were substantially more complete in cases (98.6%) than controls (70%), the severity index was constructed within cases only, with controls forming a separate reference stratum. Each of six components (symptom count, FSS, VASF, Dyspnoea-12, Nijmegen, EQ-5D) was percentile-ranked within cases; the index is the mean of available components, so partial data does not disqualify a donor. Internal consistency was assessed by Cronbach’s α. Tertiles defined mild, moderate and severe strata.

Symptoms were assigned to seven organ-system categories following the ICD-chapter scheme developed for this cohort (C. Haas Garcia and M. Qian, JCVI); all 34 symptoms map to exactly one category. Symptom clustering used Ward linkage on Euclidean distances between binary profiles, with cluster structure assessed against a null that permutes each symptom independently, preserving prevalence while destroying co-occurrence (200 permutations).

### Antibody assays

Antigen-specific IgA against SARS-CoV-2 S1, spike trimer, RBD and nucleoprotein was measured by ELISA in saliva and plasma. Coronavirus antibody responses were measured with a ProcartaPlex Human Coronavirus Ig Total 11-plex panel (Thermo Fisher, EPX110-16000-901) on a Luminex platform, reporting nine quantifiable antigens: four endemic human coronaviruses (229E, HKU1, NL63, OC43), four SARS-CoV-2 antigens (nucleocapsid, RBD, S1, spike trimer) and SARS-CoV-1 S1. MERS is included in the kit as a qualitative bead and cannot be interpolated to concentration; it is reported as net MFI only and excluded from analysis.

### Cytokine assay

Forty-five cytokines were measured with a custom LEGENDplex panel (BioLegend, CST015) in saliva and plasma. Out-of-range values were assigned the plate-specific limit of detection by the instrument software as routine quality control. Because cases and controls were assayed on separate plates, imputed limits differ between groups; analytes with ≥ 25% of values at a group-specific limit are flagged throughout and additionally analysed as detection frequency (each group scored against its own limit, two-sided Fisher exact test). Two analytes measured in controls only (NGF-β in saliva, Eotaxin/CCL11 in plasma) are excluded from all comparisons.

### Salivary microbiome

Full-length 16S rRNA was sequenced on an Oxford Nanopore platform and profiled to species level with Emu using its pre-built database, at --min-abundance 0.01. Technical replicates at the library/barcode level were pooled per donor. Samples with fewer than 10 detected taxa were excluded, leaving 130 donors. Community differences were tested by PERMANOVA on Bray–Curtis distances (999 permutations, implemented directly); differential abundance used centered log-ratio transformed counts with Benjamini–Hochberg correction.

### Salivary proteomics

Saliva was processed in six wet-lab batches, each balanced by case and control, and analysed by data-independent acquisition on a timsTOF platform with Spectronaut; DIA has become the standard for reproducible label-free quantification at this scale^72^. Protein-group quantities were log₂-transformed and median-normalized. Two runs failing quality control were removed; proteins quantified in ≥ 60% of donors (1,550 of 3,274) were retained. Because case status correlates with acquisition order (r = −0.857) and identification depth declines across the queue, all models include processing batch (balanced by group, orthogonal to run order) and per-run identification depth as covariates. A sensitivity analysis restricted to high-quality runs is reported alongside.

### Abundance stratification and contaminant handling

Mean protein-group quantity across donors was used to rank proteins by abundance. Seven entries were flagged and excluded as reagent or environmental contaminants before any abundance statistic was computed: porcine trypsin, a bacterial protease consistent with Lys-C, and five keratins. Their inclusion is not trivial — reagent trypsin alone accounted for 28.3% of total intensity and the seven together for 35.1% — so all abundance figures and statistics are computed on the decontaminated set. Ranking and program-position analyses were further restricted to the 1,549 protein groups passing the 70% detection filter, because that filter is strongly abundance-dependent (91% of the most abundant sextile analysed against 0.7% of the least abundant); program positions are therefore comparable to one another but not to the full detected proteome.

Functional-category composition used UniProt keyword and subcellular-location annotation mapped to nine categories, tested by hypergeometric enrichment against the analysed and annotated proteome with Benjamini–Hochberg correction across the tested cells.

### Protein module analysis

Functional modules were defined a priori from the categories implicated by the founding hypothesis and by the interaction structure of the hit list: epithelial junction and adhesion, mucin and glycocalyx, neutrophil granule, Rho-GTPase and phagocyte cytoskeleton, and redox. Module enrichment was tested competitively, comparing member case coefficients against all other tested proteins (two-sided Mann–Whitney U, Benjamini–Hochberg corrected across modules). Protein–protein interaction structure was retrieved from STRING v12.0 at a combined-score threshold of 0.4. Per-donor module scores are the mean of member proteins after residualization on processing batch and identification depth, each protein scaled to unit variance. The barrier-minus-phagocyte index is the epithelial module score minus the phagocyte module score. Where the index is used for classification, module membership is re-selected within each training fold (members retained at P < 0.05 on training donors only) so that held-out donors never inform module definition; the difference between fold-internal and whole-data membership is reported as the optimism gap.

### Biomarker panel

Features were restricted to assays free of the plate and acquisition-order confounds. Protein features were residualized on acquisition order, order squared, identification depth and processing batch, with the technical model fitted on the training partition only and applied unchanged to the held-out partition, so no held-out information enters the adjustment. Classification used elastic-net logistic regression with penalty strength and L1 ratio selected by grid search in an inner 5-fold loop within each outer training partition; outer evaluation was 5-fold cross-validation repeated 5–10 times. Reported metrics are computed on repeat-averaged out-of-fold predictions. Confidence intervals are stratified bootstrap percentiles (2,000 resamples); model comparisons use paired bootstrap on identical resamples. A permutation null (labels shuffled, full pipeline re-run) establishes the chance level. The nested design and permutation null together address documented optimism in classifier validation at limited sample size^71,73^. A negative control tests whether residualized proteins retain the ability to predict acquisition order.

### Host–microbe interface analysis

Genus counts were centered log-ratio transformed after replacing zeros with 0.5. Protein abundances were log2-transformed, median-normalized, filtered to proteins quantified in ≥ 70% of donors, and residualized on acquisition order, its square, identification depth and processing batch by ordinary least squares; residuals were used for all cross-layer analysis. Six protein modules were defined a priori from gene membership and scored as the mean z-score of member proteins. Genus–module associations used Pearson correlation on pairwise-complete observations with a minimum of 40 donors per edge. Between-group differences used Fisher z-transformation with group-specific sample sizes. Benjamini–Hochberg correction was applied separately within the control, case and difference test families. Global coupling strength was compared by equal-n subsampling (200 draws) against a 400-draw label-permutation null. Because the centered log-ratio transform constrains the mean linear correlation to zero, Pearson rather than Spearman was used for all compositional correlations; rank-based estimates are not so constrained and inflated the apparent effect approximately five-fold in this dataset.

### Perturbation networks and feature selection

Sample-specific perturbation networks were computed with ensemble_networkx (SampleSpecificPerturbationNetwork; 1,000 iterations, sampling size 0.618, Pearson metric, median edge statistic) using controls as the reference group, following the framework applied previously to acute COVID-19 severity^58^. Compositional transforms used the compositional package. Feature selection used clairvoyance^59^ (ClairvoyanceRecursiveFeatureElimination, v2026.6.3) with L2-penalized logistic regression. All reported accuracies place feature selection inside each outer training fold; selection on the full dataset inflated accuracy by 0.062 for Clairvoyance and 0.153 for a recursive-elimination emulation, and both values are reported for transparency. A symmetry check in soothsayer_utils was patched locally for compatibility with numpy ≥ 2.

### Statistics

Group comparisons used two-sided Mann–Whitney U tests with rank-biserial correlation as the effect size; categorical comparisons used Fisher exact or chi-square tests. Multiple testing was controlled by Benjamini–Hochberg FDR within each assay and fluid. Covariate-adjusted analyses used ordinary least squares on log₂-transformed concentrations with age, sex and BMI as covariates. Severity trends used Spearman correlation with the ordinal stratum and Kruskal–Wallis across strata. Analyses were performed in Python 3.11 (scipy, statsmodels, scikit-learn).

## Data availability

Saliva proteomics data are deposited at MassIVE (MSV000096104). Plasma Olink proteomics from the same cohort, generated independently, are available at Zenodo (10.5281/zenodo.14772494). Source data for every figure panel is provided.

## Code availability

Analysis code is available on request and will be deposited at [https://github.com/drfreire]

## Acknowledgements

We thank the PolyBio Research Foundation team, Peter Novak and Amy Proal for helpful discussions. We are grateful to the participants who contributed saliva and blood samples to this study.

## Author contributions

M.F. and D.A.P. conceived and designed the study, supervised the work, analysed the data and wrote the manuscript. C.L.D. and A.P. performed and analysed the salivary microbiome work. M.M. and H.J. performed the antibody and cytokine assays. Y.Y. performed the salivary proteomics. C.G. and Y.Q. performed bioinformatic analysis. K.L.M., K.L., S.K., S.A.J. and H.E.D. recruited participants and collected and curated clinical samples and metadata. M.B.V. contributed to interpretation and revised the manuscript. All authors read and approved the final manuscript.

## Supplementary information Supplementary figures

Fig. S1 — Genus-level co-abundance networks in controls and Long COVID, differentially rewired edges, and Clairvoyance-selected perturbation edges.

Fig. S2 — Cytokine family structure in both fluids. selection-optimism quantification.

Fig. S3 — Comparison with previously reported convalescent saliva proteins.

Fig. S4 — Hierarchical multimodal feature selection. a, Variance explained by the first principal component within each modality block. b, Number of features retained at the sweep optimum for each submodel, split by paradigm; no perturbation edges were retained by either submodel. c, Proportion of all feature selections attributable to each modality across nested cross-validation folds, per submodel. d, Accuracy for every hyperparameter and feature-set-size combination for submodel y1 (Long COVID versus control); each marker is one combination, coloured by the modality contributing the most features and shaped by regularization strength. The dashed line marks the nested cross-validated AUC. e, The same sweep for submodel y2 (moderate plus severe versus mild, within cases). f, Modality colour key and nested performance summary. n = 128 donors with all six modalities (67 Long COVID, 61 control); y2 is evaluated on the 67 cases. Detection-limit-flagged saliva cytokines are excluded from the feature space. Nested AUC is 0.865 for y1 and 0.402 for y2, the latter within a permutation null of 0.502 +/- 0.074 (P = 0.18).

Fig. S5 — Multimodal aggregate network and the severity-submodel null. a, Aggregate network for the disease submodel, built from a sample-specific perturbation network over 25 features selected per modality from five assays in 128 donors with complete data (67 Long COVID, 61 control). Each edge is a feature of the fitted logistic regression and its weight is the model coefficient; red is positive and blue negative for Long COVID. Solid edges are cross-modal and dashed edges within-modality. Node area is weighted degree and node colour is modality. Thirty edges span 24 nodes, 18 of them cross-modal; the microbiome contributes nine edges of which eight are cross-modal. The drawn network is the full-data fit, whereas the quoted fold-internal AUC of 0.885 comes from a nested run in which each fold builds its own network. b, Permutation null for the severity submodel with the pipeline rebuilt under each permuted label set; the observed AUC of 0.333 lies below every draw of a null centered on 0.492, and four candidate mechanisms were tested and excluded, so the defensible statement is that no usable severity signal was detected rather than that severity is inversely predicted.

Fig. S6 — Host–microbiome coupling in controls and in Long COVID, drawn on identical node positions so the two panels are directly comparable. Chord opacity encodes correlation strength; solid chords survive false-discovery correction and faint chords are nominal only. One edge survives correction in controls and none in Long COVID, while total coupling magnitude is comparable between groups.

Fig. S7 — Severity gradients and assay-quality panels for the antibody and cytokine assays. a, Correlation of each saliva antigen with the composite severity index; filled bars are FDR q < 0.05. b, Ratio of mean saliva to mean plasma IgA by severity stratum. c, Correlation with the composite severity index for the six strongest cytokines in each fluid; hatching marks detection-limited analytes. d, Detection frequency against each analyte’s own standard-curve limit, by group.

Fig. S8 — Microbiome panels moved from the main figure. a, Genus-level differential abundance on the centered-log-ratio scale (asterisks mark FDR q < 0.05). b, *Streptococcus* abundance by severity stratum. c, Smallest false-discovery-corrected q at each taxonomic rank, showing where signal is lost.

## Supplementary tables

Table S1 — Assay and marker inventory by fluid.

Table S2 — Per-analyte statistics for IgA, the 11-plex antibody panel and the 45-plex cytokine panel.

Table S3 — Differential protein abundance under all four adjustment models. Table S4 — Standard-curve and detection-limit audit for the cytokine panel. Table S5 — Model-family benchmark on the biomarker feature set.

Table S6 — Biomarker feasibility diagnostics, including confounded feature blocks. Table S7 — Biomarker panel coefficients and selection frequencies.

Table S8 — Confound negative-control arms.

Table S9 — Disease-elevated and health-elevated proteins with module assignment. Table S10 — Protein module definitions, membership and competitive tests.

Table S11 — Genus differential abundance and PERMANOVA at both taxonomic levels. Table S12 — Comparison with previously reported convalescent proteins.

Table S13 — Host–microbe edge statistics: per-group correlations, difference tests and cross-layer coupling permutation results.

Table S14 — Modality comparison and Clairvoyance selection results.

Table S15 — Hierarchical submodel sweep: every hyperparameter and feature-set combination with accuracy and dominant modality.

Table S16 — Modality selection frequency across nested folds, per submodel.

Table S17 — Aggregate-network edges with logistic-regression coefficients, modality pairs and cross-modal flag.

Table S18 — Weighted degree of every network node, by modality.

Table S19 — Prevalence and abundance tests for the twelve network genera, with raw P and Benjamini–Hochberg q.

Table S20 — Abundance rank position of each protein program, in the analysed and detected proteomes.

## Supplementary information

Supplementary Fig. S1 — Genus-level co-abundance networks in controls and Long COVID

Supplementary Fig. S2 — Cytokine family structure in both fluids

Supplementary Fig. S3 — Comparison with previously reported convalescent saliva proteins

Supplementary Fig. S4 — Hierarchical multimodal feature selection

Supplementary Fig. S5 — Multimodal aggregate network and the severity-submodel null

Supplementary Fig. S6 — Host–microbiome coupling in controls and in Long COVID

Supplementary Fig. S7 — Severity gradients and assay-quality panels

Supplementary Fig. S8 — Microbiome panels moved from the main figure

Supplementary Table 1 — Complete assay and marker inventory by fluid

Supplementary Table 2 — Per-analyte statistics, all assays

Supplementary Table 3 — Proteomic differential expression, all models

Supplementary Table 4 — Cytokine detection-limit imputation audit

Supplementary Table 5 — Model family comparison

Supplementary Table 6 — Biomarker feasibility diagnostics

Supplementary Table 7 — Panel coefficients and per-donor scores

Supplementary Table 8 — Acquisition-order and identification-depth QC per run (input to the Fig. 7h negative control)

Supplementary Table 9 — Disease- and health-associated protein markers

Supplementary Table 10 — Functional module enrichment and per-donor scores

Supplementary Table 11 — Two-axis integration model

Supplementary Table 12 — Convalescent-cohort protein comparison

Supplementary Table 13 — Cross-layer coupling tests, control versus Long COVID

Supplementary Table 14 — Verified reference list with supported claims

Supplementary Table 15 — Per-modality nested performance ranking

Supplementary Table 16 — *Fusobacterium* carriage tested against salivary protein module scores

## References

1. Kassymbek, S., Abduldayeva, A. & Safonov, N. Global prevalence of post-COVID-19 condition (Long COVID): a systematic review and meta-analysis of observational studies. Front. Public Health 14, 1839646 (2026).

2. Miller, C. M., Moen, J. K. & Iwasaki, A. The lingering shadow of epidemics: post-acute sequelae across history. Trends Immunol. 47, 9–18 (2026).

3. Wendt, K. et al. Biomarkers of post-acute infection syndrome: a systematic literature review. Front. Immunol. 17, 1741761 (2026).

4. Klein, J. et al. Distinguishing features of long COVID identified through immune profiling. Nature 623, 139–148 (2023).

5. Gabernet, G. et al. A multiomics recovery factor predicts long COVID in the IMPACC study. J. Clin. Invest. 135, e193698 (2025).

6. Whitcomb, L. A. et al. Blood pro-thrombotic analytes and platelet activation are associated with post-acute sequelae of COVID-19. BMC Infect. Dis. 26, 61 (2025).

7. Abdel-Moneim, A. S., Al-Balushi, M. S. & Al-Jabri, A. A. Post-COVID-19 immune dysregulation and autoimmune sequelae. Virology 623, 111017 (2026).

8. Rauf, M., Naveed, A. & Asghar, M. U. Post-acute sequelae of COVID-19: A disorder of impaired innate immune resolution - A narrative review. Clin. Immunol. 285, 110701 (2026).

9. El-Baky, N. A., Amara, A. A., Uversky, V. N. & Redwan, E. M. Intrinsic factors behind long COVID: III. Persistence of SARS-CoV-2 and its components. J. Cell. Biochem. 125, 22–44 (2024).

10. Beale, S. et al. Anti-nucleocapsid and anti-spike antibody trajectories in people with post-covid condition versus acute-only infections: a nested longitudinal case-control study within the Virus Watch prospective cohort. Nat. Commun. 16, 3686 (2025).

11. Rohrhofer, J. et al. Gastrointestinal barrier disruption in post-COVID Syndrome fatigue patients. Allergy 80, 2610–2621 (2025).

12. Zhang, D. et al. Gastrointestinal symptoms of long COVID-19 related to the ectopic colonization of specific bacteria that move between the upper and lower alimentary tract and alterations in serum metabolites. BMC Med. 21, 264 (2023).

13. Lis, V. E., Skutnik-Radziszewska, A., Zalewska, E. & Zalewska, A. Salivary biomarkers for the diagnosis of Sjögren’s syndrome: A review of the last decade. Biomedicines 13, 2664 (2025).

14. Xiong, H. et al. Integrated salivary proteomic and metabolomic analyses reveal molecular characterization and novel biomarker panels of chronic obstructive pulmonary disease. J. Proteomics 331, 105706 (2026).

15. Sun, J., Jia, Y., Wang, X., Cao, Z. & Zhu, G. Revolutionizing salivary biomarkers through machine learning and artificial intelligence. Clin. Chim. Acta 582, 120809 (2026).

16. Camici, M. et al. Salivary cortisol in long COVID: a marker of broader stress system and circadian rhythm dysregulation. Front. Cell. Infect. Microbiol. 15, 1690698 (2025).

17. Tyrkalska, S. D. et al. Salivary biomarkers as pioneering indicators for diagnosis and severity stratification of pediatric long COVID. Front. Cell. Infect. Microbiol. 14, 1396263 (2024).

18. Jang, H. et al. Persistent immune and clotting dysfunction detected in saliva and blood plasma after COVID-19. Heliyon 9, e17958 (2023).

19. Xun, Z., Zhang, Q., Xu, T., Chen, N. & Chen, F. Dysbiosis and ecotypes of the salivary microbiome associated with inflammatory bowel diseases and the assistance in diagnosis of diseases using oral bacterial profiles. Front. Microbiol. 9, 1136 (2018).

20. Caliman-Sturdza, O. A., et al. Microbiome and long COVID-19: Current evidence and insights. Int. J. Mol. Sci. 26, 10120 (2025).

21. McNaughton, A. L. et al. Fatal COVID-19 outcomes are associated with an antibody response targeting epitopes shared with endemic coronaviruses. JCI Insight 7, e156372 (2022).

22. Aguilar-Bretones, M. et al. Seasonal coronavirus-specific B cells with limited SARS-CoV-2 cross-reactivity dominate the IgG response in severe COVID-19. J. Clin. Invest. 131, e150613 (2021).

23. Joseph, J. O., et al. High transmission of endemic human coronaviruses before and during the COVID-19 pandemic in adolescents in Cebu, Philippines. BMC Infect. Dis. 24, 1042 (2024).

24. Laban, N. M. et al. A longitudinal study of antibody responses to endemic HCoV and novel SARS-CoV-2 among mother-child pairs in Zambia. BMC Infect. Dis. 25, 1610 (2025).

25. Menezes, A. et al. Seroprevalence of endemic and emergent coronaviruses among SARS-COV-2 patients and healthcare workers in Abidjan, Côte d’Ivoire. BMC Infect. Dis. 26, (2026).

26. Sayama, Y. et al. Serological analyses against endemic human coronaviruses and SARS-CoV-2 in children and adults using samples collected before the COVID-19 pandemic. IJID Reg. 13, 100485 (2024).

27. Heiskanen, A., Galipeau, Y., Little, J., Langlois, M.-A. & Cooper, C. L. Reduced seasonal coronavirus incidence in high-risk population groups during the COVID-19 pandemic. Immun. Inflamm. Dis. 12, e1342 (2024).

28. Brown, J. A. et al. Seroprofiling of antibodies against endemic human coronaviruses and severe acute respiratory syndrome Coronavirus 2 in a human immunodeficiency virus cohort in Lesotho: Correlates of antibody response and seropositivity. J. Infect. Dis. 228, 1042–1054 (2023).

29. Iijima, H., Takahashi, I. & Kiyono, H. Mucosal immune network in the gut for the control of infectious diseases. Rev. Med. Virol. 11, 117–133 (2001).

30. Zuo, F. et al. Impaired mucosal IgA response to SARS-CoV-2 in patients with inborn errors of immunity. Front. Immunol. 17, 1696834 (2026).

31. Wallen, T. E. et al. Plasma regulates homeostatic pulmonary endothelial signaling to mitigate vascular leak following polytrauma and hemorrhagic shock. Shock 66, 218–231 (2026).

32. Tanunliong, G. et al. Serological evaluation of coronavirus IgA and IgG antibodies in a repeated cross-sectional cohort of unvaccinated and vaccinated pregnant individuals over three months following SARS-CoV-2 infection. Microbiol. Spectr. 14, e0216725 (2026).

33. Swaminathan, S. et al. Plasma interleukin-27 (IL-27) levels are not modulated in patients with chronic HIV-1 infection. PLoS One 9, e98989 (2014).

34. Chen, Y. et al. SARS-CoV-2 Omicron infection augments the magnitude and durability of systemic and mucosal immunity in triple-dose CoronaVac recipients. MBio 15, e0240723 (2024).

35. Bachtiar, E. et al. The utility of salivary CRP and IL-6 as a non-invasive measurement evaluated in patients with COVID-19 with and without diabetes. F1000Res. 12, 419 (2023).

36. Yung, S. & Chan, T. M. Endothelial cell activation and glycocalyx shedding - potential as biomarkers in patients with lupus nephritis. Front. Immunol. 14, 1251876 (2023).

37. Veraldi, N. et al. Endothelial glycocalyx degradation in multisystem inflammatory syndrome in children related to COVID-19. J. Mol. Med. (Berl.) 100, 735–746 (2022).

38. Müller, M. B. et al. Endothelial glycocalyx perturbation in obstructive sleep apnea is associated with repetitive hypoxemia and immunothrombotic endothelial dysfunction. J. Transl. Med. 24, (2026).

39. Kamekura, R. et al. Inflammation-induced desmoglein-2 ectodomain shedding compromises the mucosal barrier. Mol. Biol. Cell 26, 3165–3177 (2015).

40. Inoda, A., Suzuki, K., Tomita, H. & Okada, H. Glycocalyx shedding as a clinical biomarker in critical illness. Exp. Mol. Pathol. 144, 104997 (2025).

41. Lin, Q., Shen, J., Shen, L., Zhang, Z. & Fu, F. Increased plasma levels of heparin-binding protein in patients with acute respiratory distress syndrome. Crit. Care 17, R155 (2013).

42. Aquino-Domínguez, A. S., et al. Human platelets contain, translate, and secrete azurocidin; A novel effect on hemostasis. Int. J. Mol. Sci. 23, 5667 (2022).

43. Bozaci, I. & Tatar, E. The role of azurocidin in patients with familial Mediterranean fever and AA amyloidosis and its association with cardiovascular risk factors. Int. Urol. Nephrol. 53, 531–538 (2021).

44. Jasim, F. S., Al-Ghurabi, B. H. & Abdulameer, L. A. Salivary levels of azurocidin and soluble azurophilic granules in periodontal disease. J. Med. Life 17, 205–209 (2024).

45. Antequera, D. et al. Association of salivary lactoferrin, Porphyromoras gingivalis and stress hormone levels in patients with periodontitis: a pilot study. Front. Immunol. 16, 1681095 (2025).

46. Bazarnyi, V. V., Sidenkova, A. P. & Sosnin, D. Y. Lactoferrin of oral fluid is normal and in Alzheimer’s disease: laboratory and diagnostic aspects (review of literature). Klin. Lab. Diagn. 67, 207–212 (2022).

47. Aulin, C. et al. The alarmins high mobility group box protein 1 and S100A8/A9 display different inflammatory profiles after acute knee injury. Osteoarthritis Cartilage 30, 1198–1209 (2022).

48. Donkó, Á. et al. Clinical and functional spectrum of RAC2-related immunodeficiency. Blood 143, 1476–1487 (2024).

49. Hsu, A. P. et al. Dominant activating RAC2 mutation with lymphopenia, immunodeficiency, and cytoskeletal defects. Blood 133, 1977–1988 (2019).

50. Hsu, A. P. Not too little, not too much: the impact of mutation types in Wiskott-Aldrich syndrome and RAC2 patients. Clin. Exp. Immunol. 212, 137–146 (2023).

51. Alkhairy, O. K. et al. RAC2 loss-of-function mutation in 2 siblings with characteristics of common variable immunodeficiency. J. Allergy Clin. Immunol. 135, 1380–4.e1–5 (2015).

52. Gu, Y. et al. Biochemical and biological characterization of a human Rac2 GTPase mutant associated with phagocytic immunodeficiency. J. Biol. Chem. 276, 15929–15938 (2001).

53. Yamauchi, A. et al. Rac2-deficient murine macrophages have selective defects in superoxide production and phagocytosis of opsonized particles. J. Immunol. 173, 5971–5979 (2004).

54. Lougaris, V., Baronio, M., Gazzurelli, L., Benvenuto, A. & Plebani, A. RAC2 and primary human immune deficiencies. J. Leukoc. Biol. 108, 687–696 (2020).

55. Zhong, B. et al. Human neutrophils utilize a Rac/Cdc42-dependent MAPK pathway to direct intracellular granule mobilization toward ingested microbial pathogens. Blood 101, 3240–3248 (2003).

56. Singh, R. K. et al. A role for Rab27 in neutrophil chemotaxis and lung recruitment. BMC Cell Biol. 15, 39 (2014).

57. Ramadass, M., Johnson, J. L. & Catz, S. D. Rab27a regulates GM-CSF-dependent priming of neutrophil exocytosis. J. Leukoc. Biol. 101, 693–702 (2017).

58. Alqedari, H., et al. Host-microbiome associations in saliva predict COVID-19 severity. PNAS Nexus 3, pgae126 (2024).

59. Espinoza, J. L. et al. Predicting antimicrobial mechanism-of-action from transcriptomes: A generalizable explainable artificial intelligence approach. PLoS Comput. Biol. 17, e1008857 (2021).

60. Xu, C. et al. A five-plasma protein-based algorithm for predicting incident CKD in type 2 diabetes. J. Am. Soc. Nephrol. 37, 790–800 (2026).

61. Xie, R., Herder, C. & Schöttker, B. Large-scale multi-omics enhance risk prediction for type 2 diabetes. Cardiovasc. Diabetol. 25, (2026).

62. Karmakar, A. et al. Integrative plasma proteomics and myeloid-interferon profiling reveal an AI-validated vascular-endothelial stress signature distinguishing SLE flare from remission in an Indian cohort a discovery - phase study. Front. Immunol. 17, 1819049 (2026).

63. Rydland, A. et al. Exploring differences in protein cargo of extracellular vesicles from ME/CFS patient plasma compared to healthy controls. Biochem. Biophys. Rep. 47, 102679 (2026).

64. Hoel, A. et al. Charting the circulating proteome in ME/CFS using cross-system profiling to uncover mechanistic insights. Cell Rep. Med. 7, 102647 (2026).

65. Seifert, M., et al. Extracellular vesicle protein and MiRNA signatures as biomarkers for post-infectious ME/CFS patients. Int. J. Mol. Sci. 27, 2314 (2026).

66. Keele, G. R., et al. Systematic examination of gene expression and proteomic evidence across tissues supports the role of mitochondrial dysregulation in ME/CFS. Int. J. Mol. Sci. 27, 1997 (2026).

67. Bragée, B. et al. Proteomic signatures in cerebrospinal fluid and their clinical associations in patients with ME/CFS. Sci. Rep. 16, (2026).

68. Weaver, A. J., Jr et al. Comparing the effects of various fluid resuscitative strategies on Glycocalyx damage in a canine hemorrhage model. Vet. J. 307, 106221 (2024).

69. Mendes-Frias, A. et al. Effect of type 1 diabetes on the inflammatory response in periodontal disease. Front. Immunol. 16, 1683219 (2025).

70. Andriankaja, O. M., Whiteheart, S. & Mattos, M. B. de A. Biological plausibility between long-COVID and periodontal disease development or progression. Biomedicines 13, 3023 (2025).

71. Ding, Y. et al. Bias correction for selecting the minimal-error classifier from many machine learning models. Bioinformatics 30, 3152–3158 (2014).

72. Wallmann, G. et al. AlphaDIA enables DIA transfer learning for feature-free proteomics. Nat. Biotechnol. 44, 1168–1177 (2026).

73. Vabalas, A., Gowen, E., Poliakoff, E. & Casson, A. J. Machine learning algorithm validation with a limited sample size. PLoS One 14, e0224365 (2019).

74. Proal, A. D. & VanElzakker, M. B. Long COVID or post-acute sequelae of COVID-19 (PASC): an overview of biological factors that may contribute to persistent symptoms. Front. Microbiol. 12, 698169 (2021). doi:10.3389/fmicb.2021.698169

75. Proal, A. D. et al. SARS-CoV-2 reservoir in post-acute sequelae of COVID-19 (PASC). Nat. Immunol. 24, 1616–1627 (2023). doi:10.1038/s41590-023-01601-2

76. Hu, J. et al. Diurnal and eating-associated microbial patterns revealed via high-frequency saliva sampling. Genome Res. 32, 1112–1123 (2022). doi:10.1101/gr.276482.121

77. Castellarin, M. et al. *Fusobacterium* nucleatum infection is prevalent in human colorectal carcinoma. Genome Res. 22, 299–306 (2012). doi:10.1101/gr.126516.111

78. Kostic, A. D. et al. Genomic analysis identifies association of *Fusobacterium* with colorectal carcinoma. Genome Res. 22, 292–298 (2012). doi:10.1101/gr.126573.111

79. Rubinstein, M. R. et al. *Fusobacterium* nucleatum promotes colorectal carcinogenesis by modulating E-cadherin/β-catenin signaling via its FadA adhesin. Cell Host Microbe 14, 195–206 (2013). doi:10.1016/j.chom.2013.07.012

80. Gur, C. et al. Binding of the Fap2 protein of *Fusobacterium* nucleatum to human inhibitory receptor TIGIT protects tumors from immune cell attack. Immunity 42, 344–355 (2015). doi:10.1016/j.immuni.2015.01.010

81. Bullman, S. et al. Analysis of *Fusobacterium* persistence and antibiotic response in colorectal cancer. Science 358, 1443–1448 (2017). doi:10.1126/science.aal5240

