## Supplementary figures and images for "Decoupled Host–Microbiome Associations in Saliva Distinguish Long COVID"

### Supplementary figures

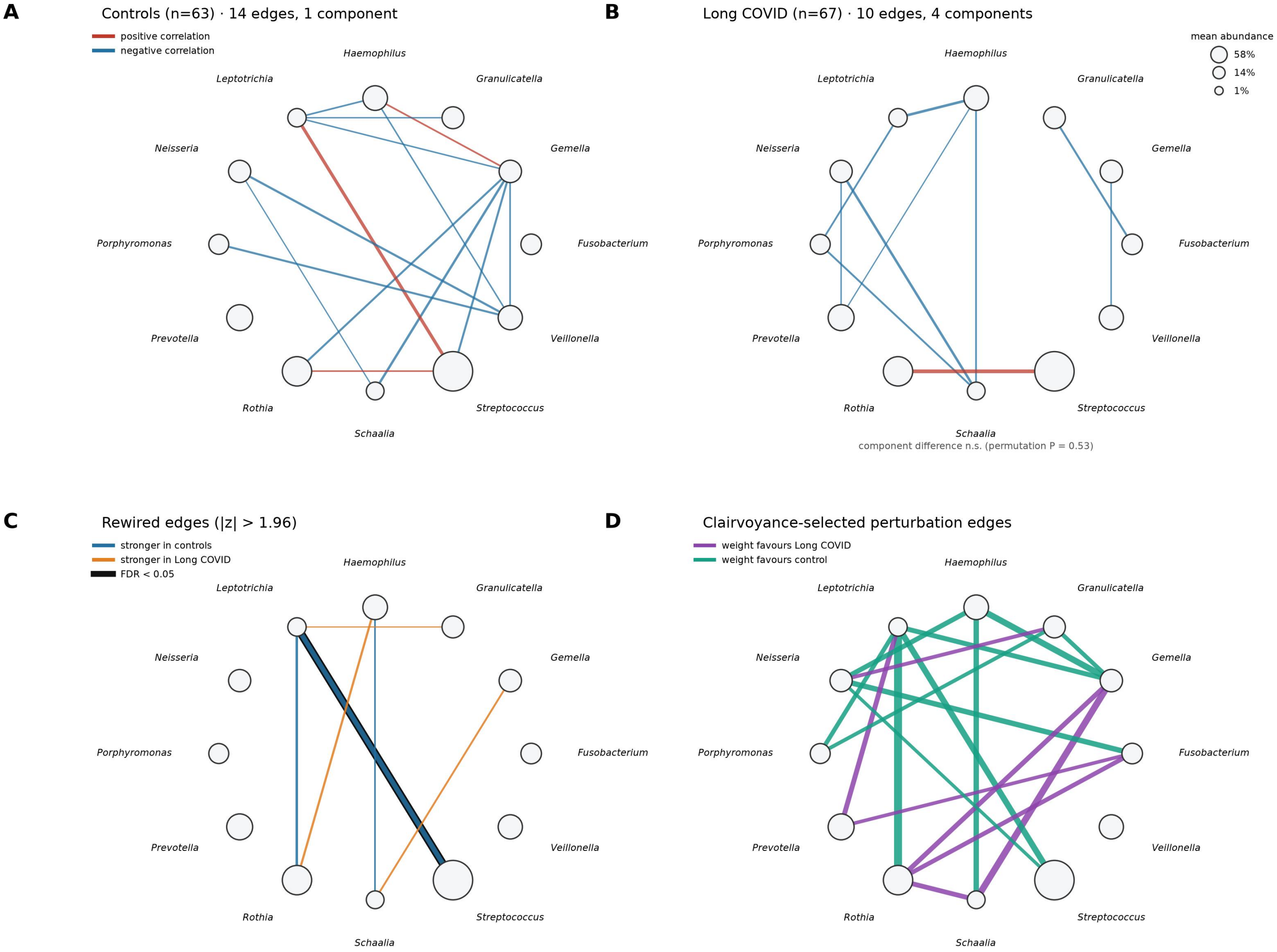

A
Controls (n=63) · 14 edges, 1 component
positive correlation
negative correlation
Haemophilus
Granulicatella
Gemella
Fusobacterium
Veillonella
Streptococcus
Schaalia
Rothia
Prevotella
Porphyromonas
Neisseria
Leptotrichia
B
Long COVID (n=67) · 10 edges, 4 components
mean abundance
58%
14%
1%
Haemophilus
Granulicatella
Gemella
Fusobacterium
Veillonella
Streptococcus
Schaalia
Rothia
Prevotella
Porphyromonas
Neisseria
Leptotrichia
component difference n.s. (permutation P = 0.53)
C
Rewired edges (|z| > 1.96)
stronger in controls
stronger in Long COVID
FDR < 0.05
Haemophilus
Granulicatella
Gemella
Fusobacterium
Veillonella
Streptococcus
Schaalia
Rothia
Prevotella
Porphyromonas
Neisseria
Leptotrichia
D
Clairvoyance-selected perturbation edges
weight favours Long COVID
weight favours control
Haemophilus
Granulicatella
Gemella
Fusobacterium
Veillonella
Streptococcus
Schaalia
Rothia
Prevotella
Porphyromonas
Neisseria
Leptotrichia

Cytokine dysregulation is compartment-specific, not systemic

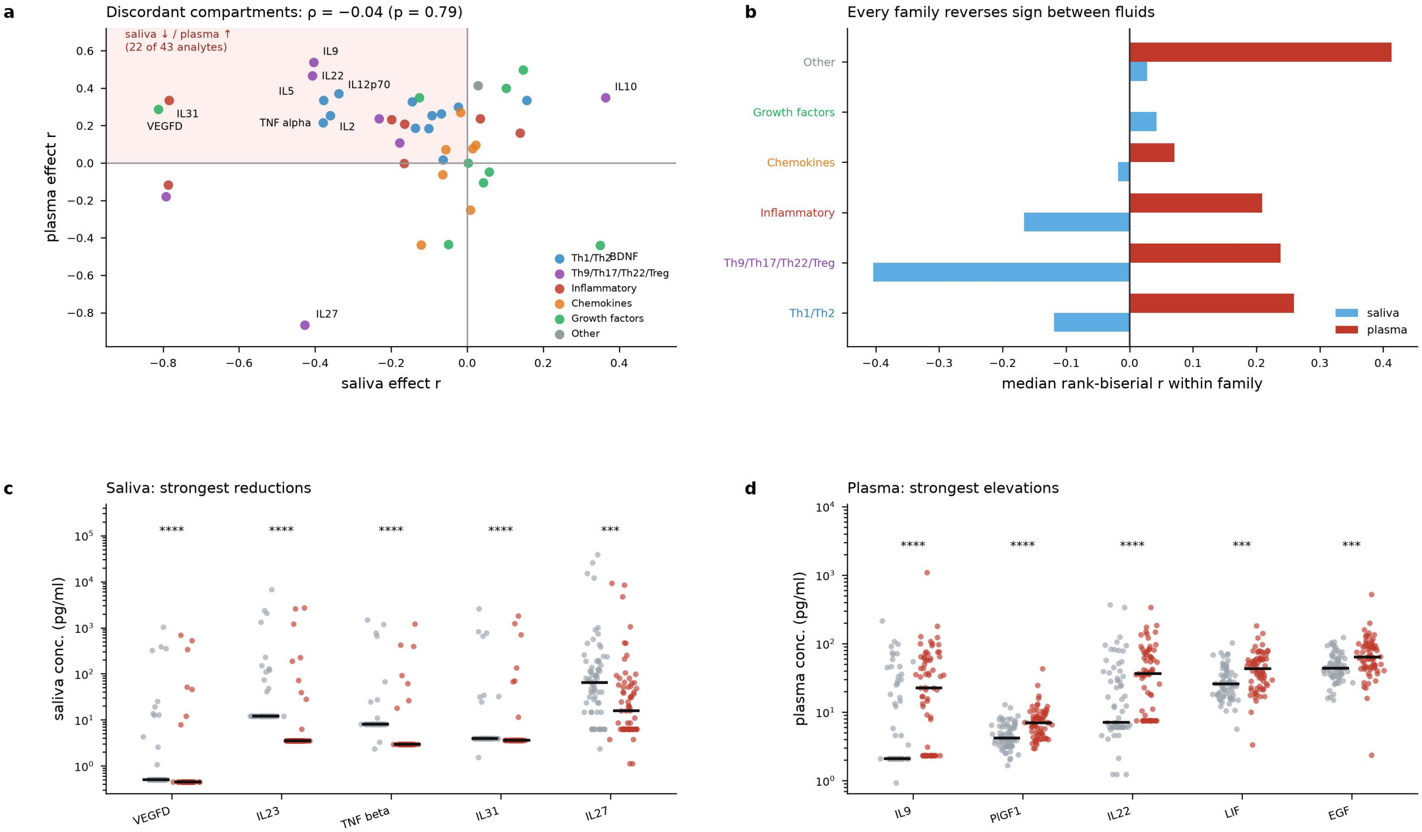

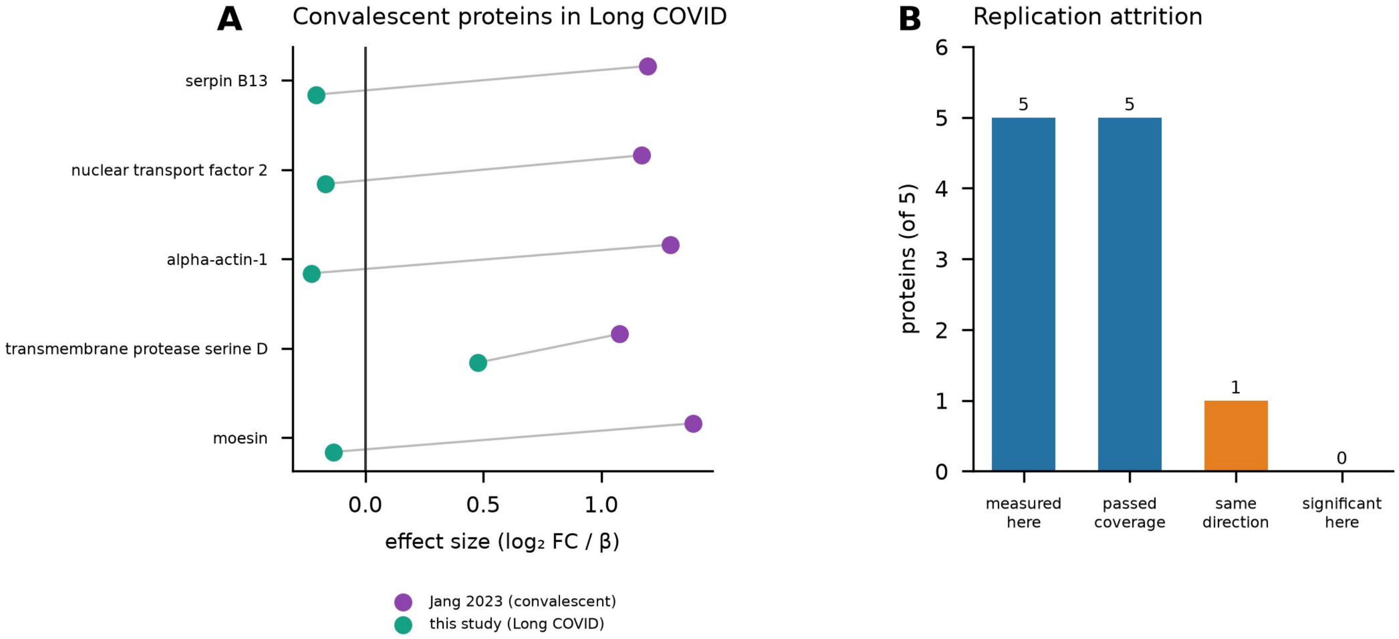

A
Convalescent proteins in Long COVID
serpin B13
nuclear transport factor 2
alpha-actin-1
transmembrane protease serine D
moesin
0.0
0.5
1.0
effect size ($\log_2$ FC / β)
Jang 2023 (convalescent)
this study (Long COVID)
B
Replication attrition
proteins (of 5)
6
5
4
3
2
1
0
5
5
1
0
measured here
passed coverage
same direction
significant here

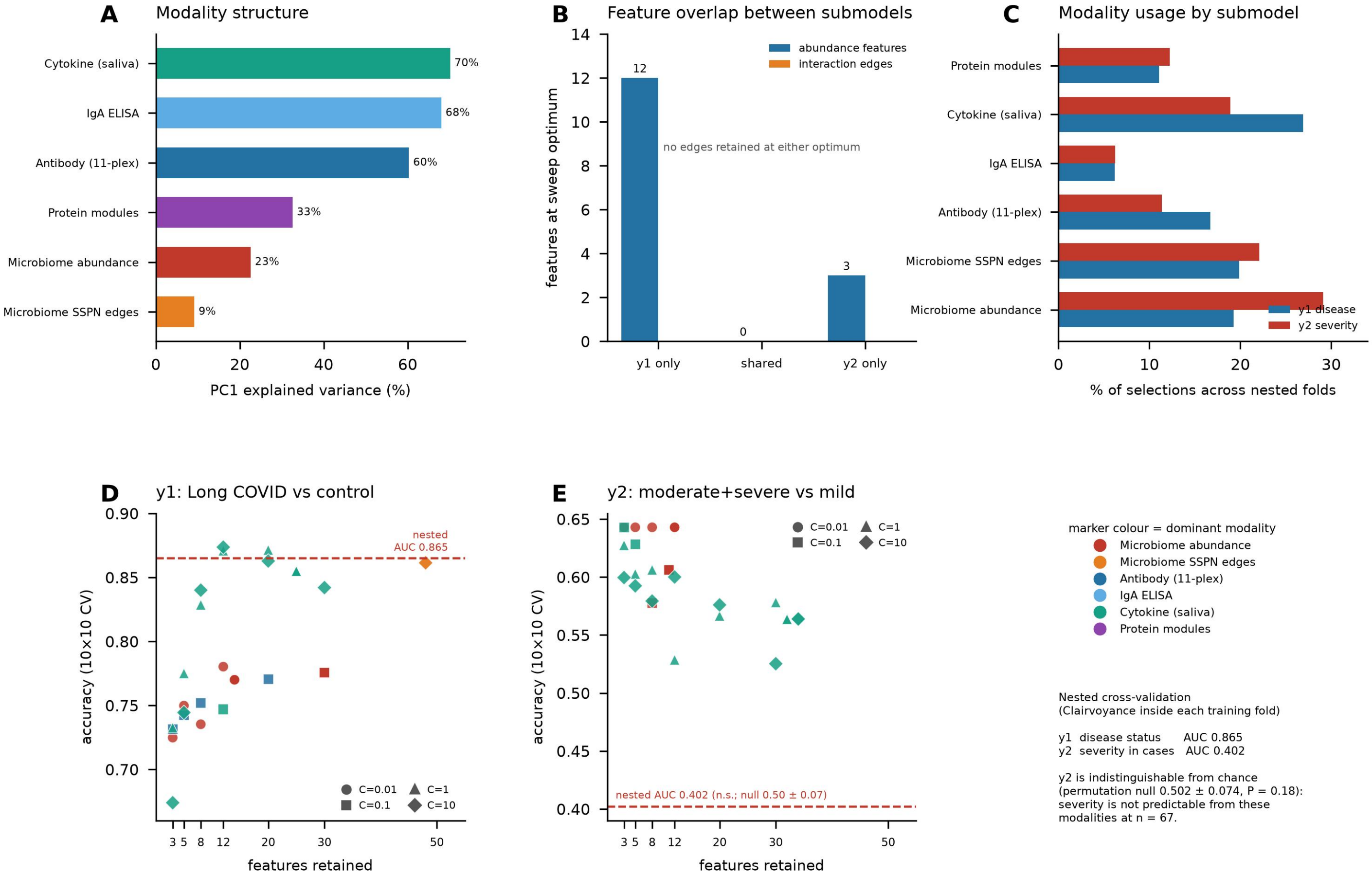

A Modality structure
Cytokine (saliva) 70%
IgA ELISA 68%
Antibody (11-plex) 60%
Protein modules 33%
Microbiome abundance 23%
Microbiome SSPN edges 9%
0 20 40 60
PC1 explained variance (%)
B Feature overlap between submodels
features at sweep optimum
14
12
10
8
6
4
2
0
abundance features
interaction edges
12
0
3
no edges retained at either optimum
y1 only
shared
y2 only
C Modality usage by submodel
Protein modules
Cytokine (saliva)
IgA ELISA
Antibody (11-plex)
Microbiome SSPN edges
Microbiome abundance
y1 disease
y2 severity
0 10 20 30
% of selections across nested folds
D y1: Long COVID vs control
accuracy (10×10 CV)
0.90
0.85
0.80
0.75
0.70
nested
AUC 0.865
C=0.01
C=0.1
C=1
C=10
3 5 8 12 20 30 50
features retained
E y2: moderate+severe vs mild
accuracy (10×10 CV)
0.65
0.60
0.55
0.50
0.45
0.40
C=0.01
C=0.1
C=1
C=10
nested AUC 0.402 (n.s.; null 0.50 ± 0.07)
3 5 8 12 20 30 50
features retained
marker colour = dominant modality
Microbiome abundance
Microbiome SSPN edges
Antibody (11-plex)
IgA ELISA
Cytokine (saliva)
Protein modules
Nested cross-validation
(Clairvoyance inside each training fold)
y1 disease status AUC 0.865
y2 severity in cases AUC 0.402
y2 is indistinguishable from chance
(permutation null 0.502 ± 0.074, P = 0.18):
severity is not predictable from these
modalities at n = 67.

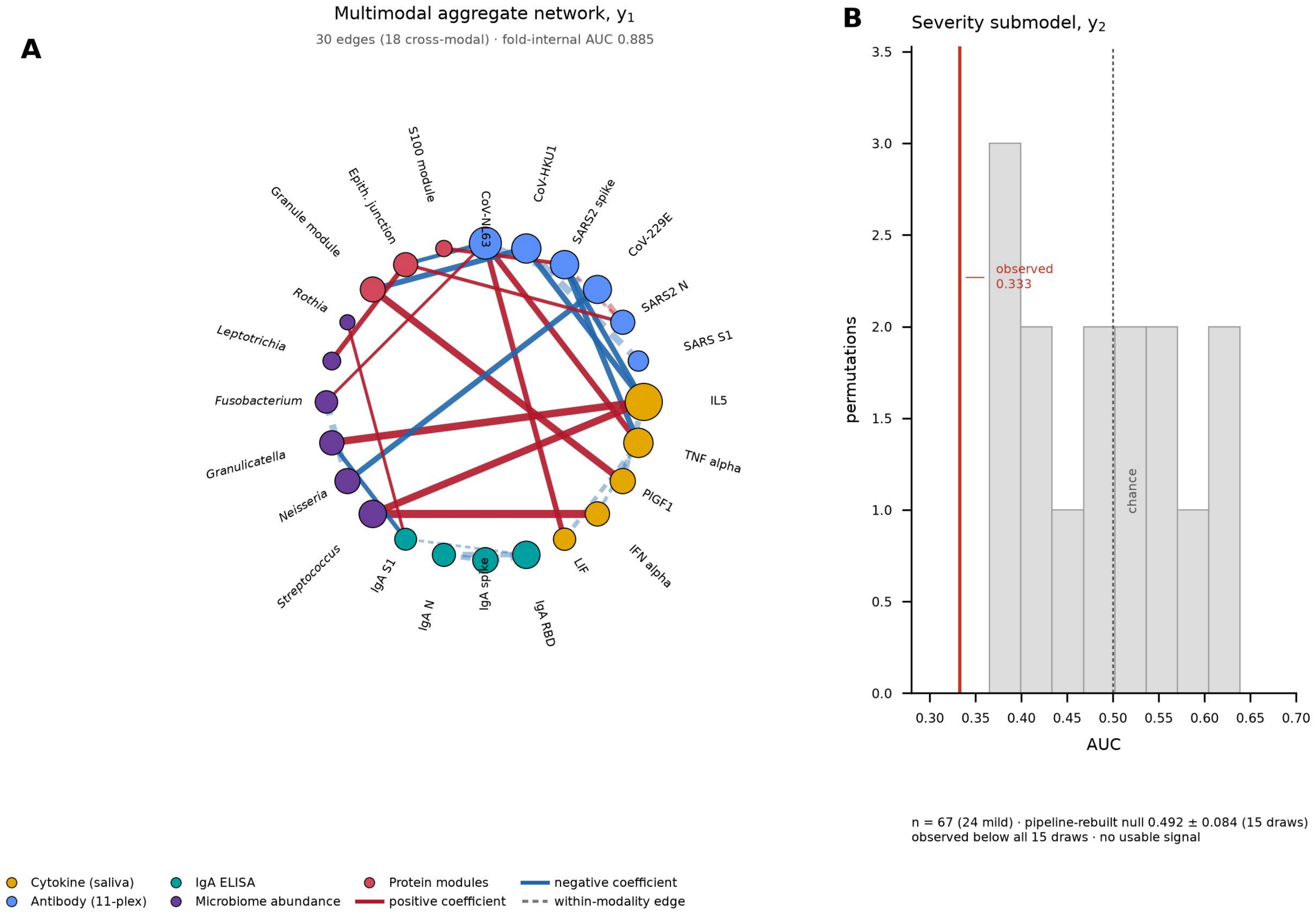

A
Multimodal aggregate network, $y_1$
30 edges (18 cross-modal) · fold-internal AUC 0.885
S100 module
Epith. junction
Granule module
Rothia
Leptotrichia
Fusobacterium
Granulicatella
Neisseria
Streptococcus
IgA S1
IgA N
IgA spike
IgA RBD
LIF
IFN alpha
PIGF1
TNF alpha
IL5
SARS S1
SARS2 N
CoV-229E
SARS2 spike
CoV-HKU1
CoV-NL63
Cytokine (saliva)
Antibody (11-plex)
IgA ELISA
Microbiome abundance
Protein modules
positive coefficient
negative coefficient
within-modality edge
B
Severity submodel, $y_2$
permutations
3.5
3.0
2.5
2.0
1.5
1.0
0.5
0.0
observed 0.333
chance
0.30
0.35
0.40
0.45
0.50
0.55
0.60
0.65
0.70
AUC
n = 67 (24 mild) · pipeline-rebuilt null 0.492 ± 0.084 (15 draws)
observed below all 15 draws · no usable signal

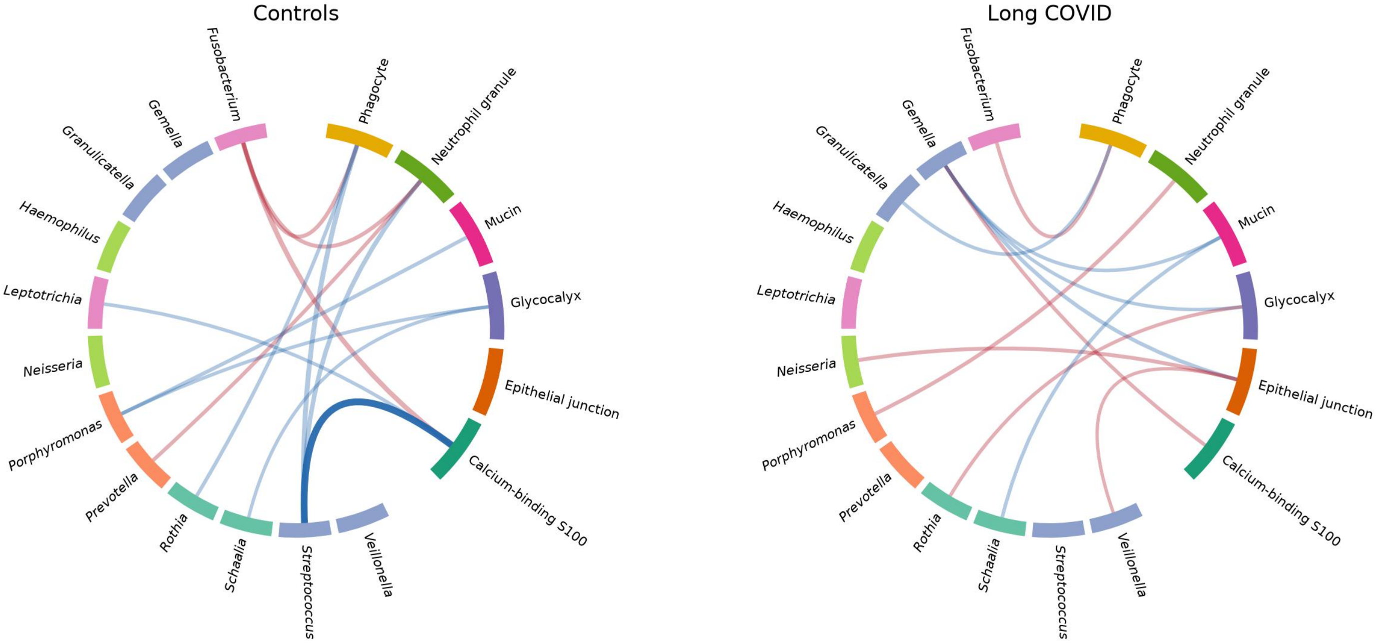

Controls
Fusobacterium
Gemella
Granulicatella
Haemophilus
Leptotrichia
Neisseria
Porphyromonas
Prevotella
Rothia
Schaalia
Streptococcus
Veillonella
Phagocyte
Neutrophil granule
Mucin
Glycocalyx
Epithelial junction
Calcium-binding S100
Long COVID
Fusobacterium
Gemella
Granulicatella
Haemophilus
Leptotrichia
Neisseria
Porphyromonas
Prevotella
Rothia
Schaalia
Streptococcus
Veillonella
Phagocyte
Neutrophil granule
Mucin
Glycocalyx
Epithelial junction
Calcium-binding S100

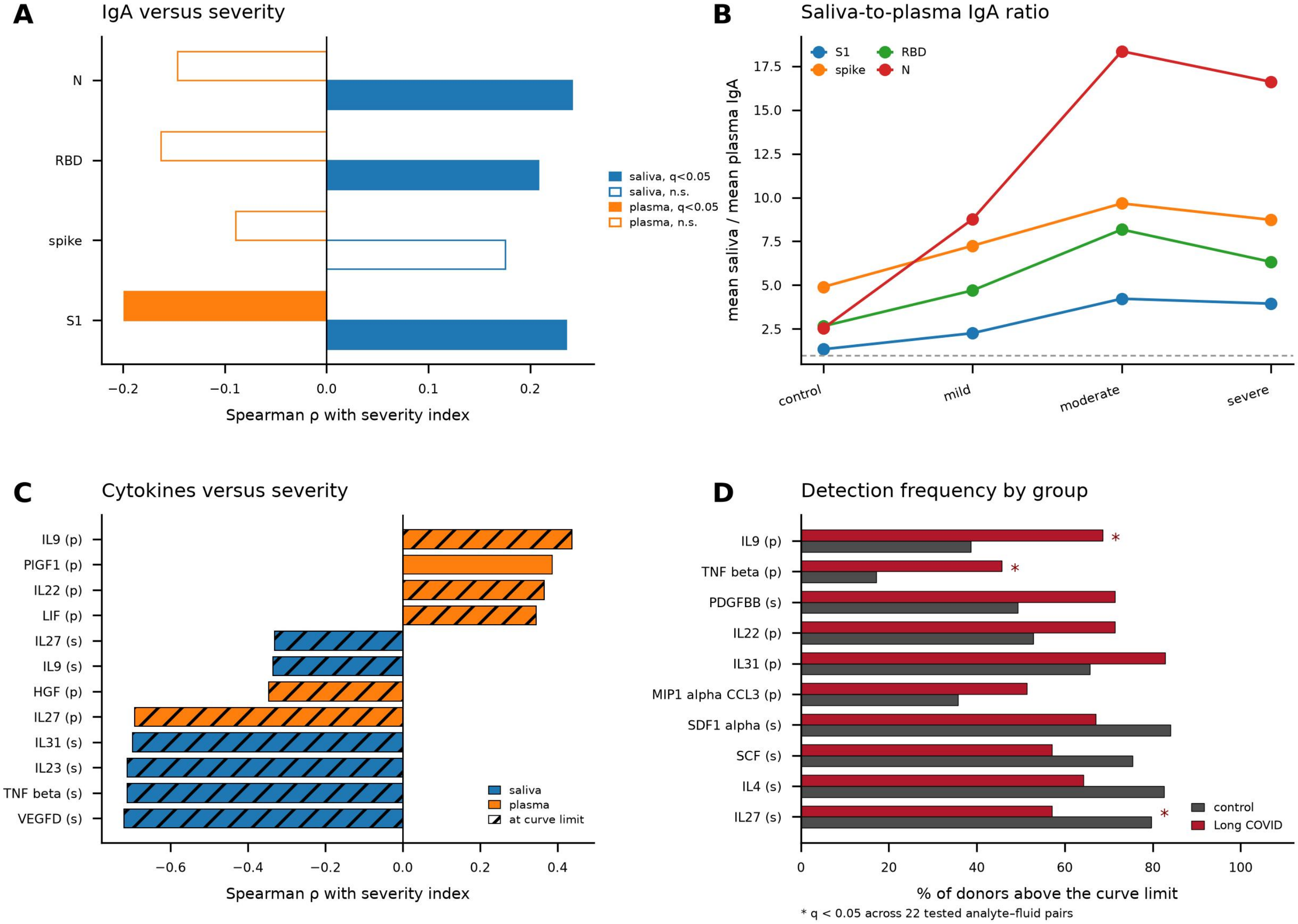

A
IgA versus severity
N
RBD
spike
S1
−0.2
−0.1
0.0
0.1
0.2
Spearman ρ with severity index
saliva, q<0.05
saliva, n.s.
plasma, q<0.05
plasma, n.s.
B
Saliva-to-plasma IgA ratio
S1
spike
RBD
N
mean saliva / mean plasma IgA
17.5
15.0
12.5
10.0
7.5
5.0
2.5
control
mild
moderate
severe
C
Cytokines versus severity
IL9 (p)
PlGF1 (p)
IL22 (p)
LIF (p)
IL27 (s)
IL9 (s)
HGF (p)
IL27 (p)
IL31 (s)
IL23 (s)
TNF beta (s)
VEGFD (s)
−0.6
−0.4
−0.2
0.0
0.2
0.4
Spearman ρ with severity index
saliva
plasma
at curve limit
D
Detection frequency by group
IL9 (p)
TNF beta (p)
PDGFBB (s)
IL22 (p)
IL31 (p)
MIP1 alpha CCL3 (p)
SDF1 alpha (s)
SCF (s)
IL4 (s)
IL27 (s)
0
20
40
60
80
100
% of donors above the curve limit
control
Long COVID
* q < 0.05 across 22 tested analyte–fluid pairs

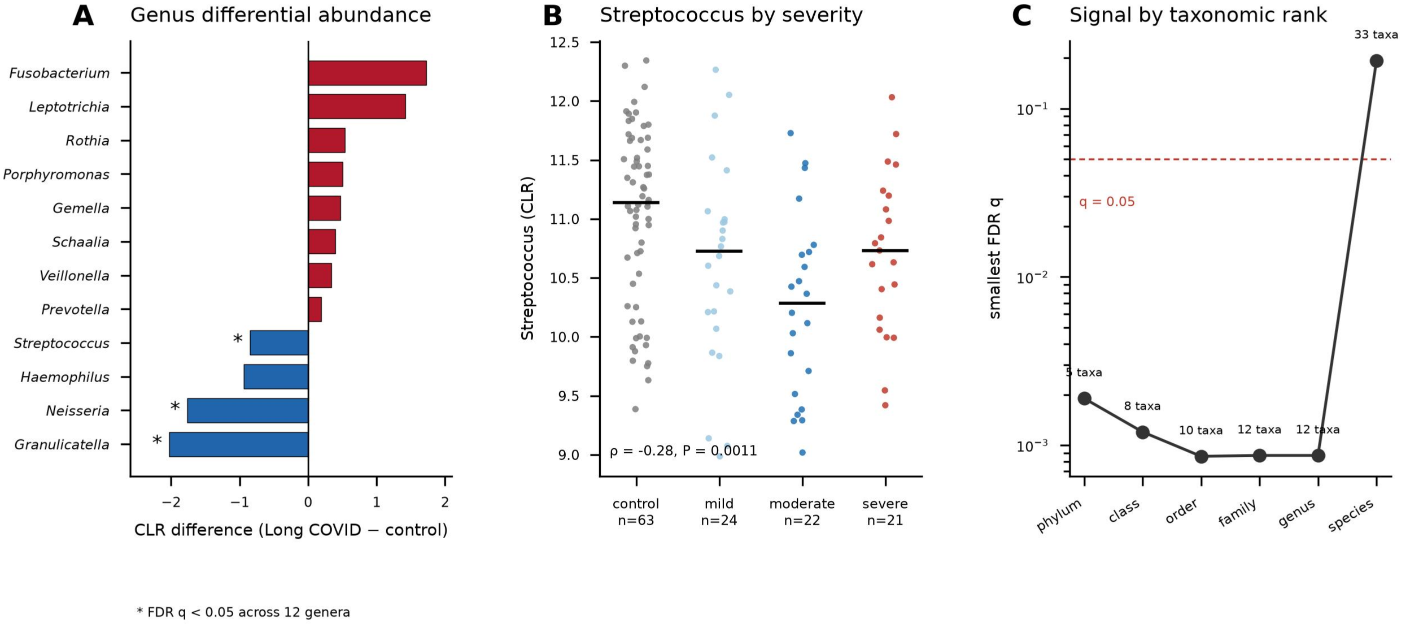

A Genus differential abundance
Fusobacterium
Leptotrichia
Rothia
Porphyromonas
Gemella
Schaalia
Veillonella
Prevotella
Streptococcus *
Haemophilus
Neisseria *
Granulicatella *
−2 −1 0 1 2
CLR difference (Long COVID − control)
* FDR q < 0.05 across 12 genera
B Streptococcus by severity
Streptococcus (CLR)
12.5
12.0
11.5
11.0
10.5
10.0
9.5
9.0
ρ = -0.28, P = 0.0011
control n=63
mild n=24
moderate n=22
severe n=21
C Signal by taxonomic rank
smallest FDR q
$10^{-1}$
$10^{-2}$
$10^{-3}$
q = 0.05
5 taxa
8 taxa
10 taxa
12 taxa
12 taxa
33 taxa
phylum
class
order
family
genus
species
